# Life History Links Patterns of Biodiversity across Traits, Space and Time

**DOI:** 10.64898/2026.12.02.770812

**Authors:** Yifan Zhang, Dillon Max, Elizabeth Koning, James A. Lutz, James O’Dwyer

## Abstract

Large-scale patterns of biodiversity, evolutionary history, and life history traits exhibit strikingly consistent behavior across scales, taxa and spatial location. But identifying robust, predictive theory to gain insight into these patterns has been scuppered by the complexity of ecological systems, both in terms of interactions among species, and how these interactions change over time. Here, we combine life history theory, competition, trait evolution, and spatial dispersal to shed light on this topic. Our framework is related to the Kardar-Parisi-Zhang equation, a model for surface growth that has formed the basis for a deep understanding of universality in non-equilibrium physics. This approach yields candidate predictions, in the limit of rare speciation and dispersal, for the scaling behavior of taxonomic diversity, population densities, and phylogenetic diversity, as well as linkages between all three of these dimensions of biodiversity. We test these predictions against simulation and against empirical patterns where data exist.

---

The hallmark of ecological systems is their heterogeneity and complexity. But at large scales, and when aggregated across many species, three consistent sets of macroecological relationships have emerged over decades of study [1]. First, biodiversity within a taxonomic group is described over a range of scales by a power law function of area [2–5]. Second, there is a range of interconnected relationships among life history traits [6–8], body size [7, 9, 10], and population sizes [11–13]. And finally, the nested structure of evolutionary history within a taxonomic group also exhibits power law scaling, whether viewed in terms of human taxonomic classification [14– 16] or using molecular data [17–19].

Theoretical approaches seeking to understand each of these patterns are widespread, but also incomplete and somewhat disconnected. Neutral models of biodiversity [20–22], where species have identical traits and compete for space, have predicted the form of species abundance distributions at local and regional scales [23, 24] and the species area curve [25, 26], but fail to accurately capture patterns of evolutionary history [18, 27, 28], shorter timescale temporal fluctuations [29– 31], or abiotically-stressed systems [32]. Moreover, with species assumed to be identical, these models say little about life history variation or the influence of body size differences, or in predicting exactly which species will tend to be abundant and which will be rare at any given spatial scale.

Meanwhile, there are numerous compelling models for the physiology of allometric relationships between individual size and other life history traits [6, 7, 9, 10, 33], which focus on the role of internal resource processing and organismal metabolic rate, typically as a function of body size and temperature. This approach has provided insight not only into the metabolism of individual organisms, but also into the capacity for a habitat to maintain a given number of individuals [34]. Predicting how resources are allocated among species in local communities is less straightforward and likely requires detailed knowledge of population dynamics and heterogeneity in competition and resource use, rather than simple governing principles [10, 35, 36]. While there has been success in predicting cross-trophic relationships in local communities between relative abundance and body-size [37–39], patterns of relative abundance among species competing within one trophic level exhibit different, more variable dependencies on body size [40, 41], and have been less well-predicted by metabolic theory [12]. Finally, these approaches based on metabolism and allometry have said relatively little about biodiversity patterns across space or time (whether the latter is on short timescales, successional timescales [42, 43], or in deeper time).

A third type of pattern, the structure of evolutionary trees, has been related to the classic idea of punctuated equilibrium [44]. Variants on this theme have been quantified in numerous ways in terms of the dynamical processes generating evolutionary trees [17–19, 45–48], but these models do not tend to introduce spatial structure or realistic ecological dynamics alongside evolution. Putting ecology and evolutionary processes alongside each other has in turn led to many models, but no universal outcome for evolutionary relationships [49–54], nor clear connections between these relationships and other patterns of biodiversity.

In short, it has been challenging to build plausible, tractable theories that connect this full range of emergent patterns. Furthermore, even in the case of individual macroecological patterns, it has been hard to know when we’ve gotten the right answer for the right reasons. We lack theoretical frameworks in ecology analogous to the renormalization group in physics [55, 56], to tell us which degrees of freedom are important and which can be safely ignored when making large-scale predictions. When a fine-grained description has the heterogeneity and complexity of an ecological system, this issue is particularly pertinent; when one can justify a broad range of plausibly-important mechanisms, we need systematic approaches to determine which mechanisms will impact a given prediction at a given scale, and which will not.

Recent progress in relating life history and competition [31, 57] suggests a path to understanding macroecological patterns via life history variation. These models combine stochastic competition for resources and disturbance with life history variation across species, leading to quantitative predictions for the way life history differences influence the outcome of competition and maintenance of biodiversity. Here, we add spatial dispersal and life history evolution to this modeling framework. The outcome is a set of interrelated candidate predictions, derived in the limit of rare speciation and dispersal: a biphasic, power law species-area relationship; predictions for relative abundances in local communities; and the structure of evolutionary trees. These patterns are closely related to the scaling behavior of the Kardar-Parisi-Zhang (KPZ) equation [58–63], a model originally derived in a completely different context, as the simplest, non-linear model of surface aggregation in physical phenomena. The KPZ equation also provides an example of a universality class for non-equilibrium processes, with distinct fine-grained processes converging on the same exponents [64, 65], and also many additional tweaks to the non-linearities falling into the same universality class [66, 67]. Taken together, our model suggests that a single life-history-derived theory may link all three types of macroecological pattern, while in the other direction it may be that generalizations of the ecological and evolutionary processes considered here will stimulate new insights into universality classes in non-equilibrium physics.

## Modeling Framework

The integration of life history differences and the population dynamics of competition has recently led to new insights into the maintenance of biodiversity [57]. Specifically, even when species have identical fitnesses and identical resource requirements [21], differences in the schedule of birth, growth, and mortality impact the outcomes of competition, with specific, complementary combinations of life history strategy optimizing the timescales over which pairs or groups of species coexist. This impact of ‘who does what when’ still persists when species depart from the absolute symmetry of equal fitness and equal resource requirements [68, 69], with life history variation acting to boost or depress biodiversity [57]. In this earlier work, it was found that the persistence time for a pair of species in a local patch is optimized when a particular condition relating their abundance to their intrinsic capacity to fluctuate in abundance over time holds. This condition can be expressed in terms of the relative abundance of each species (labeled by index *i*) in a local community, *p*_*i*_, and the amplitude of demographic stochasticity it experiences, 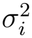. Species with so-called fast life history strategies tend to exhibit larger demographic fluctuations compared to species with slower life history strategies; this is reflected in differences in 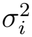, which depend on the details of the way demographic rates change throughout the lifespan of an individual. The theory tells us that species with a large intrinsic capacity to fluctuate are at a competitive disadvantage relative to low-fluctuating species, such that the probability of species *i* excluding species *j* is

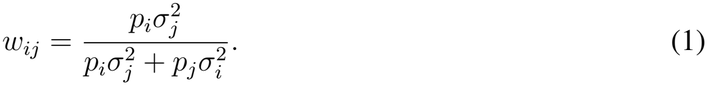

The parameter *σ*^2^ is the per-capita demographic variance of a species’ abundance per unit time, computed from its stage-structured schedule of birth, growth and mortality [57]. By analogy with the classical demographic-variance literature [57, 70], it defines an effective population size *N*_*e*_ ∝ 1*/σ*^2^, which is the variable we use in SI Appendix to derive the model below. Finally, we note that Eq. (1) is the probability of eventual exclusion in a finite patch subject to demographic noise— exclusion of one competitor is certain in the long run in the absence of immigration or speciation, exactly as in neutral theory. This theory and the role of *σ*^2^ have been tested against tropical-forest census dynamics [31] and against genomic estimates of *σ*^2^ in a temperate forest [71].

We now extend this framework to connect local patches spread across space [72–74]. We allow for local speciation events, occurring at a rate *β* (detailed in SI Appendix, Spatial Model and Kardar-Parisi-Zhang equation) such that new species may appear with different values of *σ*^2^ than their parent species. This is analogous to the standard point-speciation assumption of neutral biogeography [20, 21], and we will later report results across three orders of magnitude in *β* to show which features are sensitive to it. We introduce a distribution of potential sizes of this change characterized by a mutation size parameter, *α*, determining the maximum change in *σ*^2^, and described in detail in SI Appendix. We also allow for dispersal events connecting any two neighboring local communities, so that an individual disperses from each patch to a neighboring patch at a rate *ρ*, and the descendants of this individual either displace the resident population in that neighboring patch, or are themselves excluded. To make the spatial version of this problem tractable, we focus on the case of local communities that are almost always monodominant. This corresponds to the limit in which both invasion and speciation are sufficiently rare that competitive interactions—whether between new species and parent species, or between native species and introduced species—play out before the next invasion attempt or speciation event, leaving only one ‘winning’ species in each local patch. This is a restrictive assumption, and does leave scope for future generalizations of this model. In particular, we point out below that it likely will impact species abundance distributions. On the other hand, we regard monodominance as a reasonable initial simplification, analogous to the rare-immigration limit of spatially-explicit neutral models, and note that it is also the limit in which the pairwise rule, Eq. (1), is exact—whereas more complex multispecies local patches will tend to lead to community-dependent long-term outcomes [75].

We initially formulate this model on a grid-like landscape, where each patch is connected to all of (and only) its nearest neighbors, simplifying the process of dispersal and mixing among patches. Using a Kramers–Moyal expansion truncated at second order [65, 76], and standard methods to move to the limit of continuous space (SI Appendix), we formulate and rewrite a master equation for this process as a stochastic partial differential equation for the quantity *h* ∝ − log *σ*^2^, so that ‘height’ *h*(*x*) is a transformation of *σ*^2^(*x*) at each continuously-defined location, *x*. The result is the following stochastic PDE in one spatial dimension, with a natural generalization in two spatial dimensions:

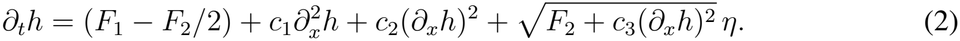

Here, *F*_1_ and *F*_2_ are constants that are proportional to speciation rate *β*, and also depend on the maximum change in *σ*^2^ in a new species relative to its parent species through mutation size *α. c*_1_, *c*_2_, and *c*_3_ are all proportional to dispersal rate *ρ*, and contain an additional dependence on patch size (via initial frequency of mutant or invader, *p*_init_ = 1*/J*, where *J* is the total number of individuals on each patch). *η*(*x, t*) is Gaussian white noise with no correlations in space or time and variance normalized to equal 1. We use the Itô convention throughout. Because all other terms depend only on derivatives of *h*, the shift *h* → *h* +(*F*_1_ − *F*_2_*/*2)*t* removes the constant drift exactly, and affects no exponent or height-difference statistic.

The form of this stochastic model closely resembles the well-known Kardar-Parisi-Zhang (KPZ) equation [58], which has been extensively analyzed in physics to understand the properties of growing surfaces with height *h*(*x, t*). Here, *h* is *not* a height, or even a population density: it is the log of a competitive trait (proportional to 1*/σ*^2^) attached to each location. The noise in Eq. (2) is the stochasticity of speciation and invasion events acting on the trait and not the effect of demographic noise on abundance. This height variable grows because competition is biased toward smaller values of *σ*^2^ (via Eq. (1)), and it spreads laterally by invasion. The nonlinear (*∂*_*x*_*h*)^2^ term encodes the phenomenon that a patch flanked by fitter neighbors on either side is invaded faster than one on a uniform slope, which is the same geometric origin as for physical surface growth in the original applications of KPZ (growth normal to the interface) and as in the clonal-fitness interpretation of [77]. In summary, “surface” here is a mathematical analogy for a trait landscape. This growth and spread cannot be instantaneous, and there is a diffusion term that in part governs the speed of spread across the landscape. This is complemented by a nonlinear dependence that arises from the nonlinear functional form for the probability that a species with smaller *σ*^2^ outcompetes a species with larger *σ*^2^. In the neutral limit *α* → 0 the height field becomes flat and species boundaries follow voter-model dynamics [25, 78]. The nonlinear term is therefore a genuinely non-neutral feature of the model, and its signature will appear in the two-dimensional roughness exponent (Results).

One notable difference between the KPZ equation and our Eq. (2) enters in the coefficient of the noise term. In the KPZ equation this coefficient is a constant, while in our case there is an additional dependence on the local gradient in life history variation via the quadratic term, (*dh/dx*)^2^. Under the KPZ scaling *x* → *bx, h* → *b*^*χ*^*h*, the ratio *c*_3_(*∂*_*x*_*h*)^2^*/F*_2_ scales as *b*^2*χ−*2^, so with *χ* = 1*/*2 in 1D the gradient-dependent part of the noise is irrelevant at large scales and Eq. (2) flows to standard KPZ. This is consistent with the large-scale matching with and small-scale departures from KPZ that we report in SI Appendix, Fig. S1. Finally, while spatial structure is a central part of the analysis of this type of equation in other contexts, here we add a new feature to this spatial model that is not typically explored in traditional models of surface growth: we track the evolutionary relatedness of species in our simulations. This allows us to generate replicate families of phylogenetic trees for a given set of parameters, and to calculate the statistical structure of these trees.

## Results

### Spatial Scaling of Life History Variation and Biodiversity

#### Spatial Scaling of Life History Variation

The spatial version of our life history model is described by the distribution of intrinsic fluctuation sizes, *σ*^2^, across a landscape. The processes of speciation and dispersal then drive variation in this parameter across space and time. In SI Appendix, we derive the form of Eq. (2), which describes the spatiotemporal dynamics of a set of heights, *h*(*x, t*), defined as a transformation *h*(*x, t*) = − log *σ*^2^(*x, t*). The form of this stochastic PDE closely resembles the KPZ equation, which in turn suggests a number of scaling behaviors that may derive from our model. For example, a key prediction of models in the KPZ universality class is that the variance in height values, sometimes known as a width or roughness of the surface defined by the heights, scales as a power law function of spatial area in steady state. We call this *w*^2^(*L*), and expect it to follow a power law relationship with linear sample size *L* of the landscape, such that *w*^2^(*L*) ∼ *L*^2*χ*^. Results from previous KPZ analyses indicate that *χ* = 1*/*2 in one spatial dimension [58]. This exponent is shared by the linear Edwards–Wilkinson equation, so the 1D panels are a check on our derivation rather than a signature of the nonlinearity. The discriminating comparison is the 2D exponent, which is approximately *χ* ≃ 0.39 (equivalently, *w*^2^ scales with area as *A*^0.39^). In SI Appendix, Fig. S1 we show evidence for these scalings in the realistic case of relatively small speciation rate. We also observe in SI Appendix, Fig. S1 a systematic departure from KPZ scaling for small areas in the 2D case, or equivalently, at small length scales in the 1D case. This scaling has a smaller exponent than KPZ and is approximately *A*^0.25^ in 2D and *L*^0.8^ in 1D. The crossover point from this small-scale behavior to KPZ scaling systematically shifts with speciation rate, with KPZ scaling exhibited at a broader range of scales as speciation rate decreases. The Kramers–Moyal truncation requires speciation jumps to be small and rare relative to invasion, heuristically *βα*^2^ ≪ *ρ* in lattice units. Hence, we might expect high-*β* departures to be more pronounced in general, but attenuated at large sample sizes.

#### Spatial Scaling of Taxonomic Diversity

Our analysis of roughness exponents solidifies the connection with the KPZ universality class, and generates a macroecological prediction for the spatial scaling of life history variation. However, we lack the highly-resolved spatially-explicit life history data to test this prediction. On the other hand, our model also makes predictions for the spatial scaling of taxonomic diversity, one of the most central and classic macroecological patterns. The species-area relationship characterizes how the number of distinct species identified (usually within a taxonomic group, guild or trophic level) changes with area sampled [79]. It can be defined more precisely in at least two ways–across islands of different sizes [80] and, more relevant for testing our model, across nested areas of increasing size within a contiguous habitat [81]. This relationship has been studied for well over a century [2, 5, 82], and is both a fundamental test of biodiversity theory, and an applied metric used to estimate the potential for biodiversity loss [83, 84] (sometimes in conjunction with the endemics-area relationship [85, 86]).

The general form of the nested species-area relationship (SAR) is expected to exhibit three distinct phases [3, 24, 26, 79]. At small, individual-level scales, where almost every new individual belongs to a new species, we expect a linear relationship. This is hypothesized to be followed by a sublinear, approximately power-law form over a range of scales [1–4, 87, 88], and then a third, also linear phase at the largest scales, beyond individual species ranges. Because the smallest scale in our current spatial model is a multi-individual patch, any predictions that arise will correspond to the intermediate and large scales of the classic three-phase relationship; the initial linear phase is blurred out. Hence, in a realistic two-dimensional patch model we might expect to see a power-law relationship at small scales, followed by linear scaling with area at larger scales. In SI Appendix, we derive the small-scale SAR *S*(*A*) ≃ 1 + *cA*^*z*^ with an exponent of *z* = 0.33 for our model using a fractal dimension argument, and where the constant *c* depends on the speciation rate, *β*, which sets the density of species range boundaries. This is within the range of exponents reported for the nested SAR (almost always within the range of 0.1 to 0.5, and more often around 0.2 − 0.4 [5, 89, 90]). The large-scale linear phase is a generic property of any model in which species have finite ranges [24, 26], and we show it for completeness rather than as a test of the model. Fig. 1 tests this prediction with numerical simulations of our spatial model (SI Appendix) and reveals both phases. We do not claim a scale-free SAR in nature, and our prediction deviates from any pure power law prediction. Instead, we find a crossover between an approximately power-law regime and a linear regime, and the location of the crossover depends on *β*.

**Figure 1:**
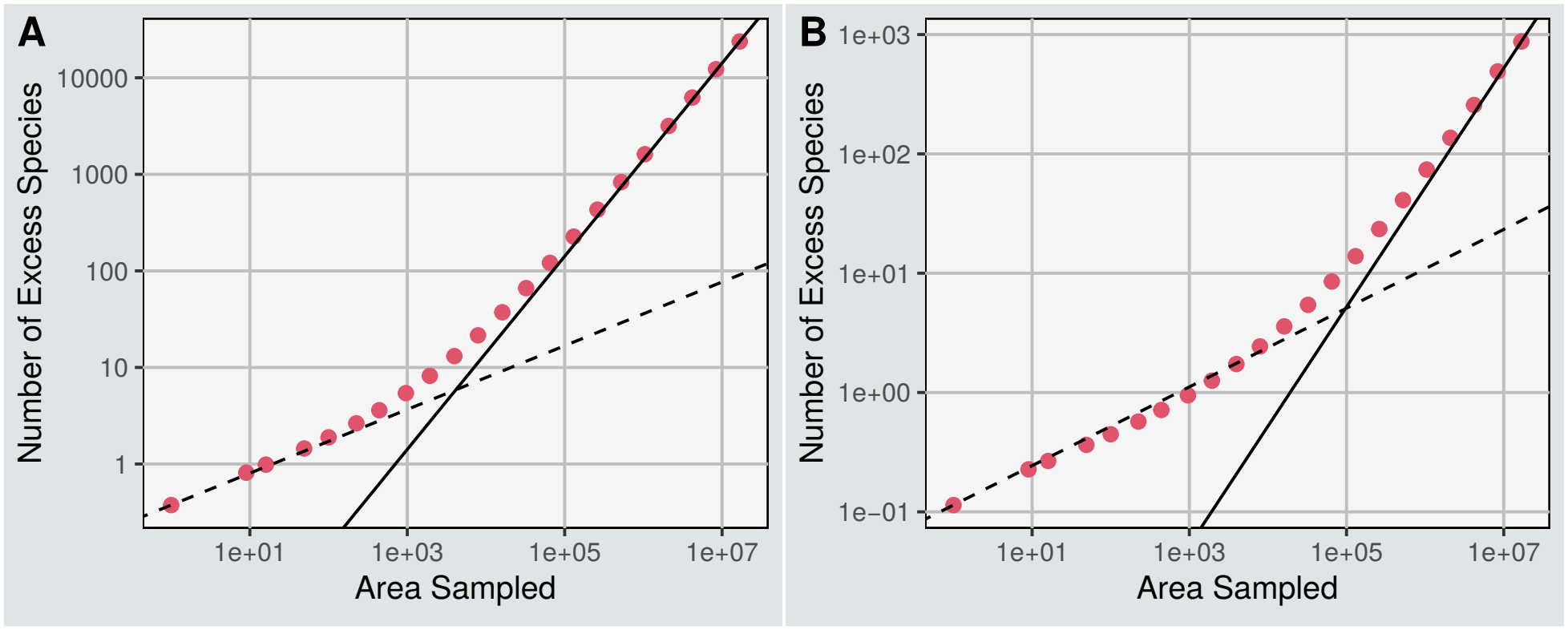
Species diversity vs area. We simulated our spatial, evolutionary process based on life history differences between species, as described in SI Appendix. Here we chose speciation rates of 10^*−*4^ (panel A) and 10^*−*6^ (panel B), and a system grid size of 4096 × 4096. For the smallest areas, the number of species in our system can never be less than 1, and our theory predicts that the excess number of species above this minimum (i.e. *S* − 1) scales predictably with area. We plot the number of excess species averaged over time intervals (separated so as to avoid autocorrelation), and 96 replicates. The small-area scaling relationship can be predicted using the fractal dimension of range boundaries in the KPZ equation [91], which leads to a predicted exponent of 1*/*3, shown in the dashed black line. At scales beyond typical range sizes the relationship becomes linear, as in any finite-range model, shown in the solid black line. The transition between these two phases occurs at a larger spatial scale with decreasing speciation rate, consistent with the findings of other mechanistic models combining speciation with dispersal (for example, spatially-explicit neutral models [24, 26, 92]).

### Local Species Densities and Life History Variation

The understanding and prediction of observed species abundances is a central question in ecology [93–95], and many modeling approaches have been used to generate plausible distributions of species abundances, ranging from purely statistical approaches [96, 97], ‘broken-stick’ models apportioning resources across species [98, 99], and models based on multiplicative noise [79, 100] or demographic noise [20, 101]. But approaches that predict the distribution of species abundances often cannot predict which species will be abundant. Many species traits could in principle determine abundances, but the use of body size and metabolism to predict which species will tend to be rare, and which abundant, has provided a simplified approach that has shed substantial, quantitative light on this question [10]. A key example is the Global Size-Density relationship (GSDR), also known as Damuth’s rule, which documents a −3*/*4-power law scaling between mammal population sizes and body sizes [11, 102]; large species are rarer than small, but with a very specific dependence on their body size. This original work was later refined and extended to apply in other taxonomic groups [103–105], and related to multiple other flavors of relationship between density and body size [12], which in part also reflect earlier work (for example on size spectra and self-thinning relationships [106]). Since metabolic rate *B*_*i*_ ∼ *M* ^3*/*4^ for body size *M* [9, 107, 108], the density of a single, monodominant species on a patch with energetic capacity *c*_0_ should scale as

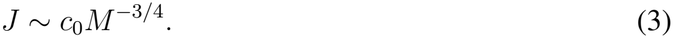

While densities in the GSDR would rarely (if ever) correspond to situations where a given species is monodominant, it has been argued in several studies that estimates of the densities used in this scaling relationship are likely higher than the average density in communities in which a given species is found, and therefore biased towards the maximum observed density for each species [12, 109, 110]. This suggests that the theoretical maximum of Eq. (3) may be part of the explanation for the observed scaling behavior documented in the GSDR.

Despite the simplicity and generality of the GSDR, the kind of size-density relationship that holds when multiple species compete for resources on a patch, the local size-density relationship (LSDR), has resisted a definitive explanation [12, 111]. Multiple studies have documented a −3*/*4 scaling in local communities [37, 38, 112], but this tends to occur when the relationship between size and density spans multiple trophic levels [10, 39]. In contrast, when many species in the same trophic level co-occur, available energy is generally *not* sufficient to predict allocation of resources across species [34]. Pagel et al. [41] brought together 72 studies of local scaling relationships within taxonomic guilds, finding substantially shallower slopes than −3*/*4. Similarly, [40] summarized multiple studies based on samples of local community data, and identified a shallow mean slope of −0.29 for the scaling of density with body size, though only when averaged across all studies. In summary, individual examples of the LSDR for species in the same trophic level tend to be much noisier than the GSDR [113], and lack a single consistent pattern. In some cases there is a (shallow) power law scaling relating abundances and body size, while in others the relationship is better described by a unimodal dependence of density on body size, rather than a power law [114].

We propose that in local communities with multiple species, competition and life history may combine to set typical species abundances and thus determine the allocation of resources across species, and that this combination can shed light on patterns like the LSDR. But how should we expect local abundances to be shaped by this combination of processes? A clue was given in earlier work, where we made a ‘life history complementarity’ baseline linking relative abundances to life history differences among species [57, 71]. While Eq. (1) indicates that populations experiencing larger population fluctuations over time are at a competitive disadvantage, these competitive outcomes will be equalized if initial relative abundances counterbalance this effect, so that species with larger values of *σ*^2^ will tend to have larger relative abundances. Specifically, if

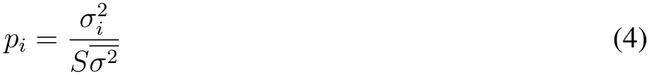

for the initial relative abundances of a group of species, we would expect equal probabilities of eventual exclusion among each pair, with no net competitive advantage for any species. (In Eq. (4), 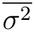 is an average across species, unweighted by relative abundance, and the normalization ensures that ∑ *p*_*i*_ = 1.) Eq. (4) is the configuration at which no species holds a net competitive advantage; it is not by itself a prediction of the stationary abundance distribution, which depends on how competition, dispersal and speciation repeatedly perturb and reset local abundances. We therefore use it as a null expectation against which to compare simulated and empirical abundances.

For a local sample in our spatial model, relative abundances are constantly adjusted and reset as competition, dispersal, and speciation play out. But we might expect configurations to be influenced by competitive equality/inequality, defined by Eq. (4), and so we hypothesize that the combination of variables 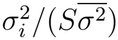 will structure relative abundances. We test this hypothesis using our spatial model, which integrates competitive differences between species driven by life history, alongside evolutionary and dispersal processes that allow for change over time. We compute relative species abundances by summing the number of patches that are occupied by each species within a larger sample. At small scales, there tends to be larger variance in species diversity, *S*, across samples, so that samples with high diversity tend to have lower relative abundances. This leads to an artifact by which Eq. (4) will appear to be true when aggregated across samples, but may not hold within any one particular sample. For this reason, we rescale both predicted and observed abundances by diversity *S*, to allow meaningful comparison across different samples. The results arising from this spatial framework are shown in Fig. 2, and show an approximately unimodal dependence of relative abundance (normalized as above) on *σ*^2^. This is consistent with the expected unimodal distributions for heights in the KPZ equation [115], and demonstrates that *σ*^2^ plays a key role in determining relative abundances in our model, though not in the linear form of Eq. (4): in the monodominant limit this baseline is not recovered, and we regard this as a result rather than a confirmation. We note that the location of the peak is not informative, but the asymmetric fall-off on either side is another result, and the narrow *x*-range reflects the small spread of *σ*^2^ within a sample at the speciation rate shown.

**Figure 2:**
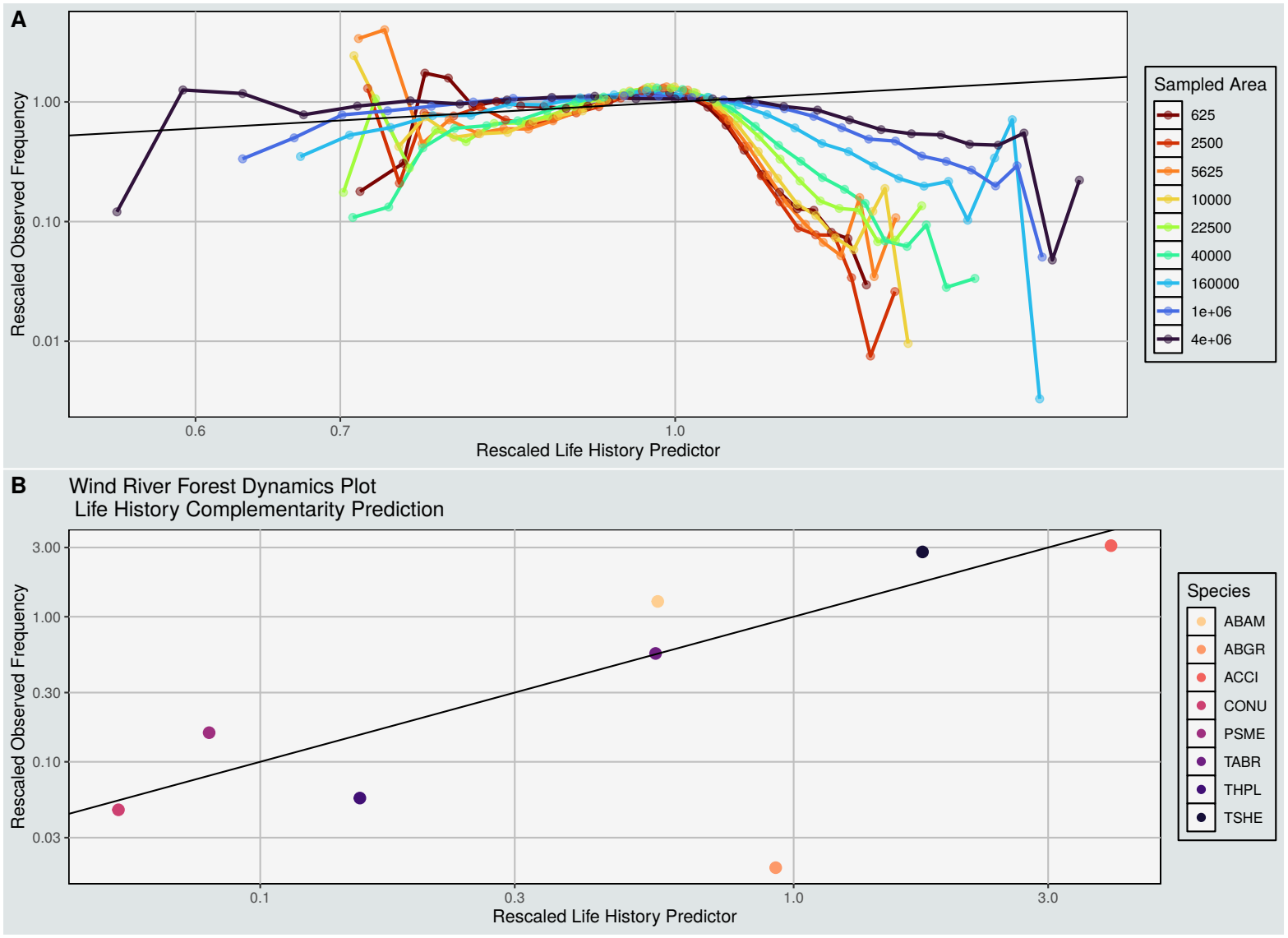
Local Community Abundances and Life History. We simulated our spatial model and sampled relative species abundances in square areas, as described in SI Appendix. The data shown here are for speciation rate 10^*−*4^, and a 2048 × 2048 landscape. Based on our life history complementarity baseline, we computed a rescaled predictor of relative abundance for species *i*: 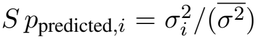. We grouped observations corresponding to bins of similar *S p*_predicted_, and computed the average relative abundance for species within each bin, also averaged over spatial locations and replicates. The line is the 1:1 baseline of Eq. (4). Panel A shows that observed relative abundances exhibit a distinct, unimodal dependence on *p*_predicted_. Panel B plots the same relationship for eight species drawn from an empirical temperate forest plot in Washington State [71].

On the other hand, this unimodality means that we don’t observe a linear relationship between relative abundance and *σ*^2^ in this model, which is in contrast with examples in empirical communities. *σ*^2^ was recently quantified using genomic data from eight species in a temperate forest community [71], and in Fig. 2 we plot the dependence of relative abundance on *σ*^2^ alongside our simulation results. While the behavior of the simulation results clearly departs from both the empirical data and the prediction of Eq. (4), we think that it is notable that there is still a clear dependence on *σ*^2^, and this may provide a basis for future conjectures for what determines relative species abundances at large scales. More general extensions of our model, with some degree of local mixing (for example, when dispersal rate is high enough that multiple species will tend to co-occur on each patch), might modify this result. Whether such generalizations fundamentally change this unimodal dependence represents an important future direction.

As an illustrative heuristic rather than a derived result, we return to the local size density relationship. For the many populations and communities where the LSDR has been described, we typically lack a direct measure of *σ*^2^ via either direct estimates of demographic rates across life stages, or via population genomic data. But body size and demography are in broad terms very tightly linked. For example, for life histories with one well-defined life stage, and populations undergoing a birth/death process with zero net growth, *σ*^2^ is proportional to mortality rate. Mortality rate in turn scales with body size, *M* , as *M*^*−*1*/*4^—a relationship shown to hold across a broad range of taxonomic groups [7, 116–120], and also supported by predictions drawn from theory [10]. Putting these two dependencies together, our spatial model would imply a unimodal dependence on *M* at small (and large) scales, consistent with cases where unimodal behavior has been reported in the LSDR literature. Our complementarity baseline predicts that *p*_*i*_ will scale on average in proportion to *M*^*−*1*/*4^ for such populations, which would be consistent with the shallow power-law scaling of the LSDR that appears in other empirical studies. Whether or not life history complementarity actually appears as the outcome in any generalization of our spatial model, these observations suggest the potential for a new set of linked tests relating community abundances, demography, and body size.

### Scaling in Evolutionary History

The same simulations that generate the spatial patterns above also generate a genealogy of species over time. This means that evolutionary tree structure is a third, independent observable of the same process, obtained at no extra modeling cost. Evidence for power law scaling in evolutionary history dates from at least as early as the 1920s, where the human classification of taxa into genera exhibits a power law distribution for the number of species per genus [14–16, 121]. I.e. the number of genera containing *S* species is approximately proportional to *S*^*−*1.5^, within a larger taxonomic group. This provides some historical context for scaling behavior in evolutionary history, but these classic relationships could be skewed by biases in human taxonomic classification—for example the ‘principle of balance’ [122], which biases human decision-making in assigning species to genera. Our empirical comparison will therefore be to a *molecular* phylogeny of 74,531 vascular plants (Fig. 3), rather than to taxonomic species-per-genus counts.

**Figure 3:**
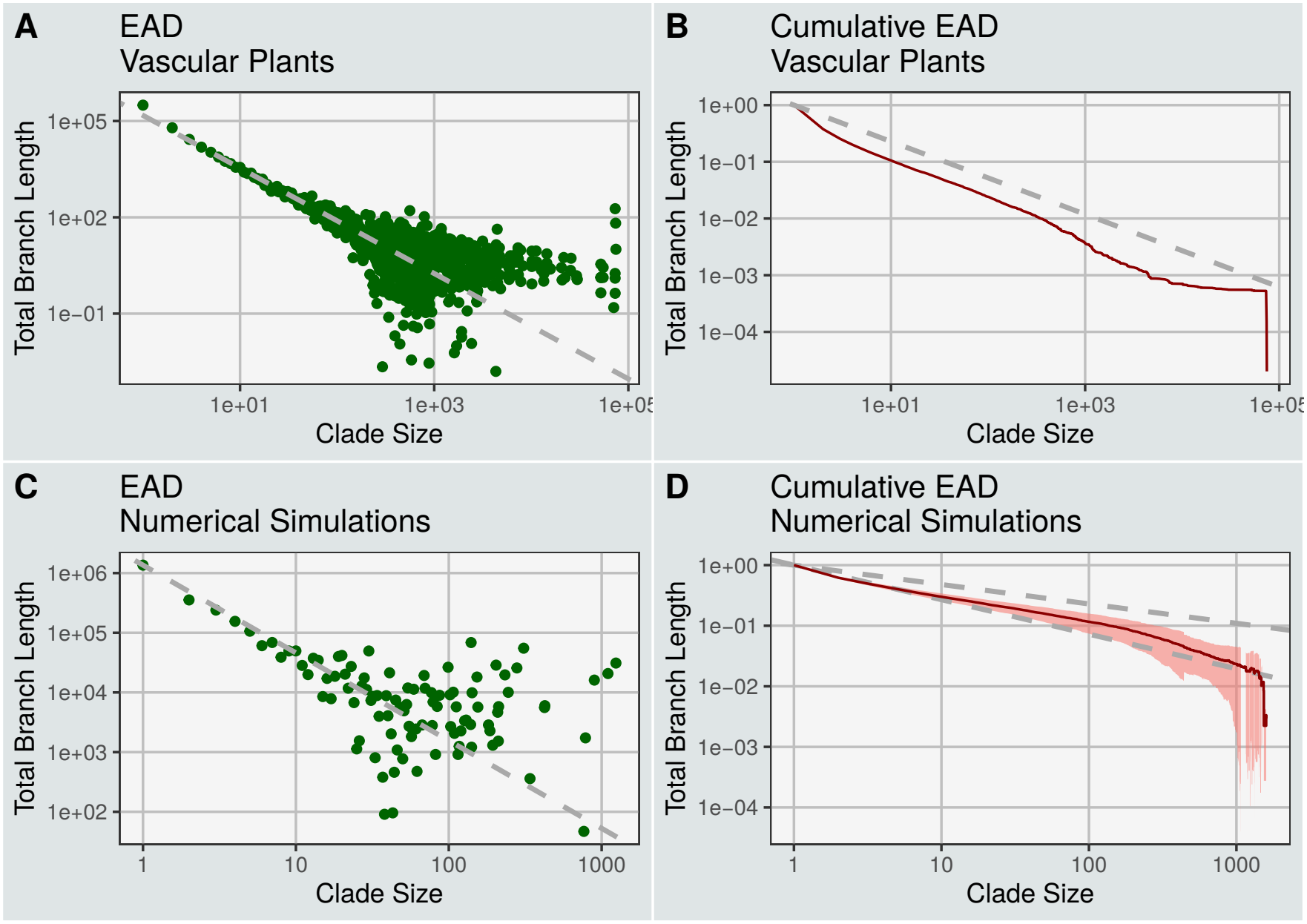
Evolutionary history. Upper panels (A,B) show the Edge-length Abundance Distribution (EAD) and cumulative distribution [17] for 74,531 vascular plants [127, 128]. The EAD provides a quantitative generalization of earlier species-genus distributions [14–16, 129], and is described in SI Appendix. For this tree, we fit an exponent using maximum likelihood [130], implemented using the ‘powerlaw’ R package. This approach is applied to the raw EAD data by slicing branch length into small segments, and computing the probability of a given segment being associated with *k* downstream tips based on the assumption of a power law probability distribution ([18], Appendix D). The global plant EAD exhibits a maximum likelihood exponent of −1.64, shown as a dashed gray line on Panel A, with the maximum likelihood power law extending from clade size of 4 upward. These fitted values are similar to the parameters fitted in earlier analyses for microbial phylogenies [17, 18]. Panel B plots the EAD cumulative distribution for the same data. Lower panels (C,D) show the EAD and cumulative EAD for numerical simulations drawing from our spatially-explicit life history model, based on a 2D 1024×1024 grid, with speciation rate 10^*−*4^, and 96 replicates. Panel C shows the distribution for a single example of one of these trees, with maximum likelihood power law plotted as a dashed gray line (and fitted exponent of −1.47), while Panel D shows the cumulative distribution for all 96 simulated phylogenetic trees generated by our spatial numerical simulations. Plotted is the mean cumulative EAD across these replicates, with ribbon widths representing one standard deviation either side of the mean. EAD exponents were fitted using [130], and fall between −1.32 and −1.57, shown overlaid on the cumulative distributions using gray dashed lines.

To characterize this scaling behavior using molecular data, we previously introduced the Edge-length Abundance Distribution (EAD) [17, 18], described in SI Appendix. We denote this distribution by a function *S*(*k*), where *k* is the number of tips downstream of a given tree node—in effect, *k* is the total diversity of the clade defined by this node. The function *S*(*k*) is then defined as the sum of the subtending branch length of all nodes with *k* descendant tips, illustrated in SI Appendix, Fig. S2. This definition of the EAD plays an important role in understanding the phylogenetic diversity contained in random samples from a tree, and is also equivalent to the site frequency spectrum calculated in a model of an infinitely-long genome evolving along the tree, making it possible to derive the form of the EAD for any specific models of phylogenetic structure where the site frequency spectrum is known [47, 123, 124]. This allows us to outline several important baselines that help put our results in context. First, for trees with an exponentially-growing number of tips, known as Yule trees, *S*(*k*) ∼ *k*^*−*2^. Second, in the case of a constant number of species over time, with no net competitive advantage for any clade over any other, *S*(*k*) ∼ *k*^*−*1^ (the Kingman coalescent). A final baseline occurs when a constant number of species is maintained at any one time, but individual clades can have a temporary net fitness advantage over others [47]. This results in exponential growth of these clades within the larger tree, lasting until new, faster-growing clades outcompete them. Such trees are related to the Bolthausen-Sznitman coalescent [47, 125] (BSC), which, like Yule trees, exhibit a scaling of *S*(*k*) ∼ *k*^*−*2^. The BSC is an example of a tree with multiple mergers [126], which approximate the temporary, rapid diversification of individual clades.

In earlier work, we found that the EAD exhibits a power law scaling behavior for microbial communities [17, 18], so that *S*(*k*) ∼ *k*^*−γ*^ with exponents *γ* close to 1.5, and not adhering to any of the baseline expectations above. In Figure 3 we demonstrate a new result for a globally-sampled plant tree, comprising 74,531 vascular plant species. The EAD from this tree exhibits a power law scaling behavior, with a fitted exponent *γ* = 1.64, where the fitting procedure is based on maximum likelihood, and is described in the Figure 3 caption, and in more detail in SI Appendix. We go on in Figure 3 to show that phylogenies emerging from the numerical simulation of our spatial model also exhibit a power law EAD, with exponents close to *γ* ≃ 1.5. The simulated and empirical EADs share a power-law form and an exponent in the same range, which is consistent with, but does not establish, a common mechanism. We present it instead as a target for analytical work on tree structure in this class of models based on life history variation, competition, evolution and invasion. This in turn raises the question of whether the phylogenies deriving from our model also exhibit universal behavior, like the spatial scaling relationships documented above. It would be more satisfactory to have analytical results for tree structure from our model to more carefully probe the similarities in structure with the vascular plant phylogeny. To our knowledge there has been no prior investigation of evolutionary relatedness in non-equilibrium spatially-explicit, stochastic models, but we hope that these observations might stimulate further investigation.

## Discussion

Macroecological patterns structured by life history, spatial scale, and evolutionary history have been well documented in the ecological literature, with many possible models used to generate the scaling relationships observed in these domains. However, it has been challenging to find common principles that might link and ultimately underlie all three types of relationship. Recent work has shown that life history, when combined with stochastic competition leading to disturbance and release of resources, leads to a key, emergent parameter impacting coexistence and biodiversity. We call this parameter *σ*^2^, and interpret it as the intrinsic propensity for a population to fluctuate in size over time. When this tendency to fluctuate differs between species, our theory predicts that the population with smaller typical fluctuations will tend to win out. Here, we explored the ramifications of this result for three classic macroecological patterns. Specifically, we used the theory to explain relative abundances in local communities, and generated a potential link between these relative abundances and body size for taxa where body size and population fluctuation sizes are tightly related. This in turn generates a connection with the global and local size density relationships, which have been extensively documented [11, 12, 40, 41, 102]. We also show that this theory results in a power-law species-area relationship, again replicating patterns documented across a broad range of taxa [2, 3, 5, 89, 90], and that it results in a power law scaling of nested evolutionary relationships, consistent with previously-documented empirical phylogenetic patterns [18, 131]. Finally, we extended these known phylogenetic patterns using a global molecular plant phylogeny [127, 128], and compared its structure with phylogenies simulated using our model.

Our approach is based on taking a limit of equal fitness and equal resource requirements for species within a larger taxonomic group, leaving stochastic processes as the key determinant of the outcome of local competition. There are important generalizations of this where fitness and niche differences are more important, but taking this limit allows us to identify an important baseline for more general theory, and at the same time goes beyond neutral models, which have little to say about metabolism and demographic variation. Focusing on the case in which a single species dominates each spatial patch, we extend the earlier theory to incorporate speciation events—which can alter life history strategies—as well as invasion, allowing one species to exclude another in a neighboring patch. Putting these processes in a spatial context yields a connection with the Kardar-Parisi-Zhang (KPZ) equation for non-linear surface growth, drawn from physics, and we show that our model dynamics converge on KPZ-like behavior, for a ‘surface’ defined by life history variation. This provides one route to an approximately power-law regime in the species–area curve: fractal range boundaries with *D*_*f*_ = 4*/*3 give *S* − 1 ∝ *A*^1*/*3^ over the range of scales for which most windows contain at most one boundary [91]. This also extends a connection with previous models of species-area curves that have assumed species ranges have smooth boundaries to the case of species ranges with fractal boundaries [132]. Because competition always favors smaller fluctuation sizes, the mean of our height variable drifts upward without bound and nothing in the model penalizes an arbitrarily slow life history. This contrasts with real fast–slow axes, which are bounded by fecundity, generation-time and mortality trade-offs. Since the drift can be removed, all results reported here (roughness, SAR, rescaled abundances, tree shape) depend only on height differences and are unaffected. But a bounded or trade-off-constrained version of the trait dynamics is the natural next step and would change the absolute distribution of *σ*^2^.

We see a unimodal dependence of relative abundance on the amplitude of population fluctuations, so that relative abundance peaks for intermediate amplitudes of demographic noise. Reinterpreting this in terms of body size, and the influence of body size on demographic fluctuations, our framework can be related to the local-size-density relationship [12]. We predict a very noisy relationship between relative abundance and body size for any given sample, but we also predict average trends that can be consistent with both the power law (if the range of body sizes sampled is small) and unimodal relationships (if the range of body sizes is larger) previously documented for this relationship. Our model was limited by looking at species abundances sampled from monodominant patches, and these results can and likely would be modified if dispersal rates were higher and each patch were typically of higher diversity than in our spatial model. Finally, we generate phylogenetic trees arising from this spatial and evolutionary process. Prior work has demonstrated that there is a nested, scaling structure of evolutionary relationships, both using human-classified taxonomic hierarchy [14, 16], and using molecular data for microbial groups [18, 131]. We show that this power law scaling extends to globally-sampled vascular plants, and then show that our model generates the same kind of nested relationship. We are not aware of other models in the KPZ universality class where hierarchical tree structures are generated and their structure predicted, but the power law scaling of the edge-length abundance distribution suggests intriguing potential connections between models of surface growth, and mathematical models of phylogenetic tree structure [18, 47, 124, 126].

In summary, our analysis proposes a common framework linking three classic macroecological and macroevolutionary patterns, with connections to both classic patterns of biodiversity, and the potential to be extended to more recently documented scaling behaviors [133]. To make our approach tractable we’ve taken the limit of rare speciation and invasion, meaning that local patches are typically close to monodominant. The value of this advance thus lies less in the precise matching of empirical exponents, or in comprehensive predictions for the full range of possible models. On the other hand, we are able to connect all three patterns in a common, ecologically-realistic framework, primarily following from Eq. (1), while also creating a link to the theory of non-equilibrium universality in physics [90, 134]. The next steps within this framework will likely generalize our model results by making precise connections with empirical data across space, and through time. The kind of data needed to span these patterns will require both census and genomic data taken across large spatial scales, and such generalizations may also have the potential to identify novel universality classes in non-equilibrium dynamics that may be of relevance both within and beyond ecology.

## Materials and Methods

Full details of the model derivation, numerical simulations and analyses are provided in SI Appendix.

## Acknowledgements

We thank Scott Robinson, Sabrina Russo, and Morgan Ernest for helpful comments on scaling relationships in multiple datasets. Simulations were supported in part by the Illinois Computes project which is supported by the University of Illinois Urbana-Champaign.

## Author Contributions

Y.Z., D.M., and J.O. designed the project, and contributed to analyses and writing. E.K. contributed to analyses and writing. J.A.L. contributed to data collection and writing.

## Data Availability

Forest plot data used in Fig. 2 is drawn from [71]. Data used to generate evolutionary scaling relationships in Fig. 3 is drawn from [127, 128]. Code used to generate simulations and figures will be deposited in a Zenodo repository with a permanent DOI prior to publication, and is currently accessible at: github.com/yifan0/stochastic_competition_git.

## SI Appendix

Life History Links Patterns of Biodiversity across Traits, Space and Time

Yifan Zhang, Dillon Max, Elizabeth Koning, James A. Lutz, James O’Dwyer

### Materials and Methods

#### Life history, *σ*^2^ and effective population size

The competitive rule in Eq. (1) is derived in [1]; here we summarize the argument so that the present paper is self-contained, and make explicit the sense in which 1*/σ*^2^ acts as an effective population size.

##### Life history and demographic variance

Each species *i* is described by a stage-structured projection model: a set of life stages with stage-specific rates of survival, growth to the next stage, and reproduction. In a local patch with fixed total size *J* (set by resource availability), individuals die or are removed by disturbance, and the vacated resources are recolonized by offspring of the individuals present. For a single species at demographic steady state, the net per-capita growth rate is zero, but the abundance of the species fluctuates because births, deaths and transitions between stages are stochastic. We define 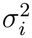 as the resulting variance in the change of abundance of species *i*, per individual and per unit time, at demographic steady state. For a life history with a single stage and a birth–death process with birth rate equal to death rate *d, σ*^2^ = 2*d*; for structured life histories, *σ*^2^ is a function of the full projection matrix, and faster life histories (higher turnover) have larger *σ*^2^ [1]. The total variance in abundance of species *i* per unit time is then 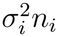, where *n*_*i*_ is its abundance.

##### Two species in a patch

Consider two species, *i* and *j*, with equal mean fitness and equal resource requirements, so that *n*_*i*_ + *n*_*j*_ = *J* is conserved, and let *x* = *n*_*i*_*/J* be the frequency of species *i*. On timescales longer than a generation (so that stage structure has equilibrated and each species’ abundance fluctuations are characterized by 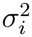 and 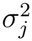 alone), and for *J* large enough that *x* changes by small increments, *x* performs a diffusion. Its infinitesimal variance, *b*(*x*), follows from the variances of the two species’ abundance changes, which must be compensated by one another to keep *J* fixed:

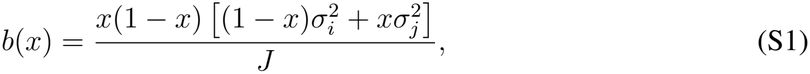

and the conservation of *J* together with the unequal variances induces a drift in the Itô sense,

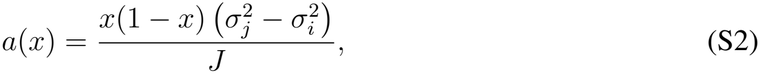

favoring the species with smaller demographic variance. This is the same mechanism by which variance in offspring number acts as a selective force in population genetics [2], here arising from life history rather than reproductive strategy.

##### Absorption probability

With no immigration or speciation, *x* = 0 and *x* = 1 are absorbing, and one species is eventually excluded with certainty, exactly as in neutral theory. The probability that species *i* is the eventual winner, starting from frequency *x* = *p*_*i*_, is obtained from the scale function of the diffusion [3]: with 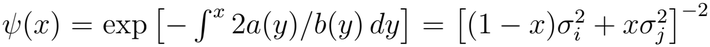(up to a constant),

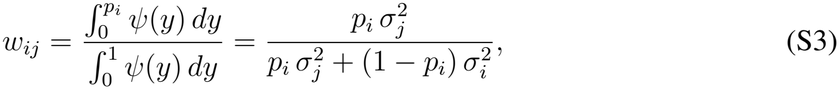

which is Eq. (1) with *p*_*j*_ = 1 − *p*_*i*_. The result is independent of *J* and depends on the two life histories only through the ratio 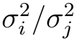.

##### Effective population size

In the classical theory of demographic stochasticity [4], the strength of drift experienced by a population of census size *n* and demographic variance *σ*^2^ is that of an idealized population of size *N*_*e*_ = *n/σ*^2^ (in units where the idealized population has unit demographic variance). Applied to a monodominant patch, 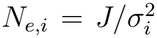, and since *J* is the same for every patch, we may equivalently write *N*_*e*_ ∝ 1*/σ*^2^. Substituting into the expression above gives

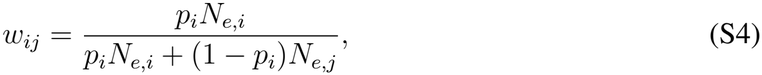

which is the form used throughout the remainder of Methods (Eq. (S5)). Because the dynamics below depend on the *N*_*e*_ values only through such ratios, *N*_*e*_ is defined up to a global multiplicative constant; this is why in the simulations *N*_*e*_ is not bounded by *J* and should be read as an effective competitive parameter rather than a count of individuals.

##### Conditions

The reduction to Eq. (1) requires (i) equal mean fitness and resource use, so that the only systematic force is variance-induced; (ii) a separation of timescales between within-generation demographic dynamics and changes in relative frequency, so that each species’ fluctuations are summarized by a single 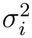 and (iii) *J* large enough for the diffusion approximation.

Under these conditions the rule is pairwise; in patches containing several species, the outcome is in general community-dependent [5], which is one reason we restrict attention to the monodominant limit.

#### Spatial Model and Kardar-Parisi-Zhang equation

We first consider a one-dimensional version of our landscape of size *n* with the corresponding invasion and speciation processes. For this case, the system is described by the probability *P* ({*N*_*k*_}, *t*) that we have a set of effective population sizes given by *N*_*k*_ in each cell, *k*, at time *t*. Here, effective population sizes are inversely proportional to *σ*^2^.

At the core of any such stochastic process is the rate of transition between any two states, where here, a state is defined as the set of effective population sizes across the whole landscape. The transition rates take the general form *W* ({*N*}, {*N*^*′*^}), for a transition from state {*N*^*′*^} to state {*N*}. In our model, both speciation and invasion occur when a single individual enters a resident-occupied patch—either as a mutant offspring arising on that patch (speciation) or as a disperser from a neighboring patch (invasion).

In the main text, we assume invasion and speciation events are rare enough that competition between the introduced individual and the resident community on a patch concludes *before* the next individual arrives. This means that there is almost always only a single species, with one value of effective population size, on any given patch at any given point in time. The critical step is determining the outcome of competition between the new individual and the resident population, given their effective population sizes. In short, the transition rates will depend first on how often speciation or invasion are attempted, and second on the probability of the outcome of competition at late times. The rates *β* and *ρ*, as stated in the main text, define the former: *β* is the rate per patch at which a mutant offspring (a new species) arises, and *ρ* is the rate per patch at which a disperser is sent to a neighboring patch, divided equally among the neighbors (so *ρ/*2 per neighbor in one dimension). The key piece of theory defining the outcome of competition derives from [1], where it was shown that the probability of a population with initial frequency *p*_init_ and effective population size *N* excluding a population with frequency 1 − *p*_init_ and effective population size *N*^*′*^ at late times is

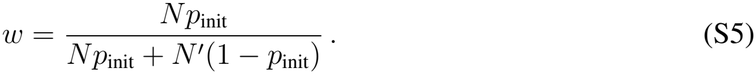

In what follows, we replace the notation *p*_init_ with *p* for simplicity, and effective population sizes will be denoted by their spatial location (*i, j* or *k*). Note that for point speciation, and for single individuals attempting invasion of a patch, *p* can be further simplified to *p* = 1*/J*. We also note that while Eq. (S5) was derived under the assumption that life history would determine differences in effective population size, in principle other mechanisms resulting in the same transition rates will give rise to a similar downstream analysis. Eq. (S5) then implies that the probability of a new species outcompeting its parent species at site *j* is:

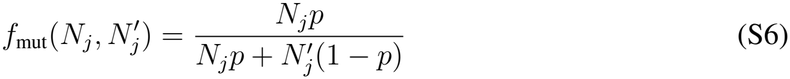

where *N*_*j*_ is the effective population size of the mutant. Similarly,

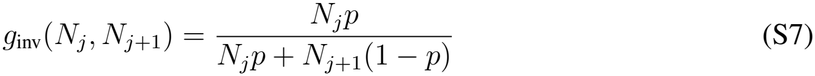

is the probability that an individual from the population at site *j* attempts *and* successfully invades (and hence overwrites the value of *N*_*j*+1_) at its neighboring site, *j* + 1.

Putting all of this together yields a master equation. Its structure is as follows. A speciation event at site *j* produces a daughter species with effective population size *N*_*j*_*ξ* or *N*_*j*_*/ξ*, with *ξ* drawn uniformly from [1, 1 + *α*] and the two directions equally likely; the daughter replaces the parent with probability *f*_mut_. The total rate of leaving the current state by successful speciation, summed over all sites, is *F*_0_. An invasion event copies the value *N*_*j*_ into a neighboring site *j* + 1 (or *j* − 1) with probability *g*_inv_; the state after a successful invasion therefore has *N*_*j*_ = *N*_*j*+1_, which is the origin of the Kronecker delta in the gain term below, and the integral over *ν* sums over the values the invaded site could have held beforehand. The total rate of leaving the current state by successful invasion is *G*. In general form:

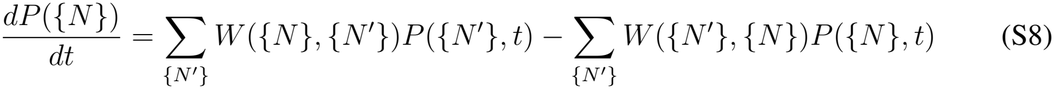

where we can now specify the form of the transition rates *W* ({*N*}, {*N*^*′*^}). The result is that the invasion and speciation processes lead to dynamics described by the following master equation:

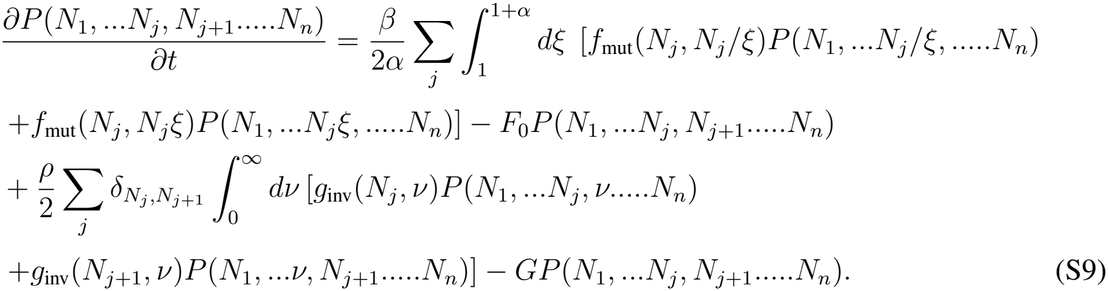

Here, *β* is the rate per patch at which speciation occurs and *α* describes the distribution of speciation effects on effective population size at any given site. Specifically, we assume that new species have equal probabilities of having a larger or smaller effective population size than their parent species, and that the maximum change in effective population size is limited by *α*, with uniform probabilities of change both between 1 and 1 + *α* for increases in effective population size, and between 1 and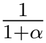for decreases. We further define:

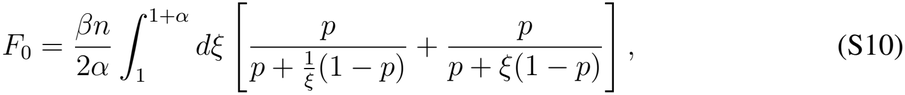

while similarly

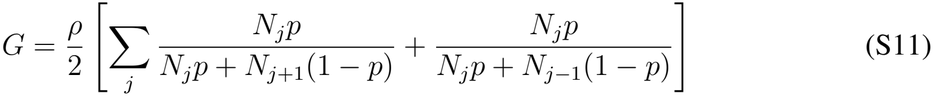

gives the sum over all transitions out of the focal state due to successful invasions.

Using the Kramers–Moyal expansion [6] for a master equation of this form, truncated at second order, we next derive the Fokker–Planck approximation:

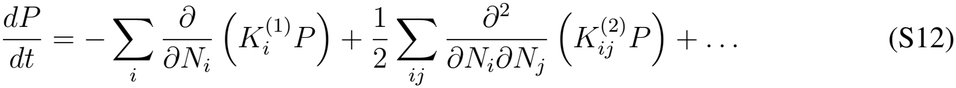

where the coefficients 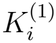 and 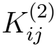 are given by:

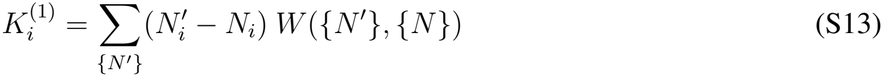

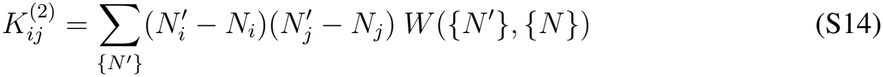

Using this formulation applied to our master equation, we have that:

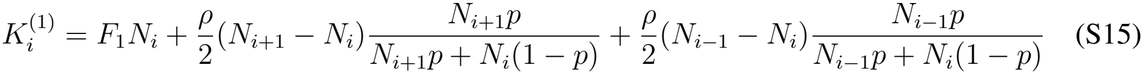

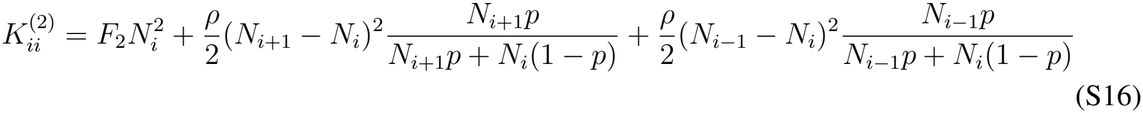

for constants

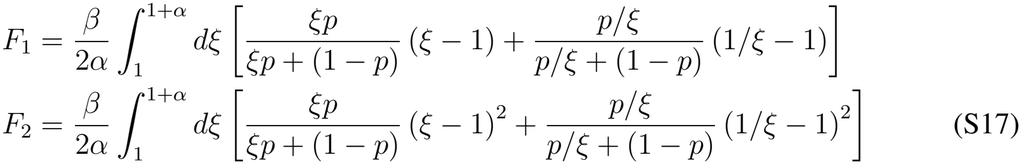

arising from the distribution of speciation effects. (Note that *F*_1_ and *F*_2_ are single-site coefficients and, unlike the total escape rate *F*_0_, do not carry a factor of the system size *n*.) To leading order in *α, F*_1_ ≃ *βpα*^2^(3 − 2*p*)*/*6 and *F*_2_ ≃ *βpα*^2^*/*3. Truncating the Kramers–Moyal expansion at second order is controlled when individual jumps are small: for speciation this requires *α* ≪ 1, and because an invasion changes *N*_*i*_ by an amount of order the local difference between neighboring sites, it also requires that speciation be rare relative to invasion so that such differences remain small—heuristically *βα*^2^ ≪ *ρ* in lattice units. We return to this condition when interpreting departures from KPZ scaling at high speciation rate. Taking the continuum limit and replacing effective population size, *N*_*i*_, with a smooth function, *N* (*x*), we have that for cell separation Δ:

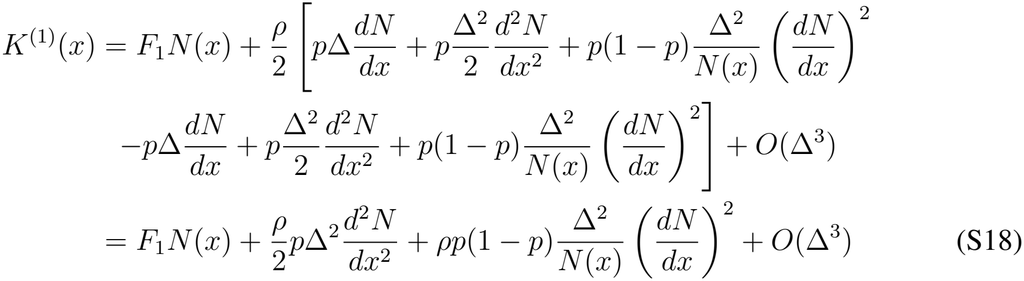

while similarly

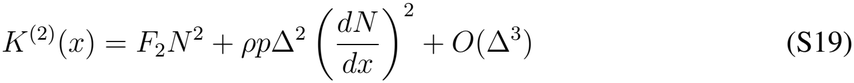

This formulation is then equivalent to the Langevin equation

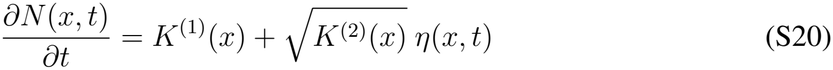

for Gaussian white noise *η*. Dropping terms of order Δ^3^ and higher, we have:

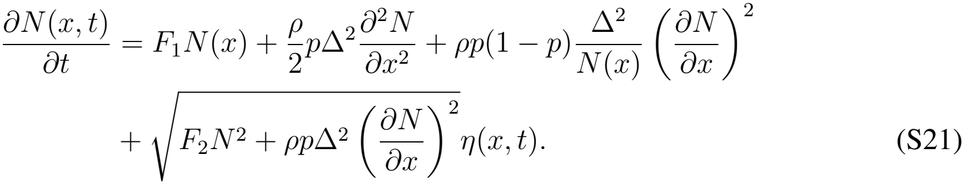

Eq. (S20) is an Itô equation, so to change variables to the ‘height’ *h*(*x, t*) = log *N* (*x, t*) we use Itô’s formula, 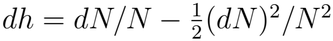 with (*dN*)^2^ = *K*^(2)^*dt*, together with the identities *∂*_*x*_*N/N* = *∂*_*x*_*h* and 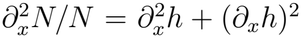. The Itô correction contributes −*F*_2_*/*2 to the constant drift and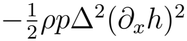 to the gradient-squared term; the latter exactly cancels the (*∂*_*x*_*h*)^2^ generated by 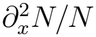 in the diffusion term, leaving:

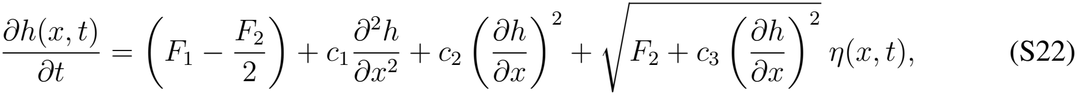

with

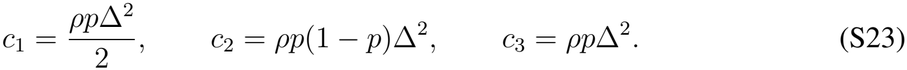

Here the constants *F*_1_, *F*_2_, *c*_1_, *c*_2_ and *c*_3_ depend on the speciation process (via rate *β* and distribution of effect sizes), patch size (via initial frequency of mutant or invader, *p*) and invasion attempt rate, *ρ*; we use the Itô convention throughout. As a shorthand, the *F* parameters are proportional to *β* with an additional *α* dependence, while the *c* parameters are all proportional to *ρ*, and all are positive for 0 *< p <* 1. Two further remarks. First, *c*_1_*/c*_3_ = 1*/*2 independently of *p* and *ρ*. Second, the constant drift is positive, *F*_1_ − *F*_2_*/*2 ≃ *βpα*^2^(1 − *p*)*/*3 *>* 0 to leading order in *α*, reflecting the bias of competition toward larger *N*_*e*_; because every other term in Eq. (S22) involves only derivatives of *h*, the shift *h* → *h* + (*F*_1_ − *F*_2_*/*2)*t* removes it exactly, and it cannot affect any exponent or any statistic of height differences. This is the continuum expression of the invariance of the microscopic dynamics under a global rescaling *N* → *λN* , which holds because the competition probabilities depend on the *N* ’s only through ratios. We also note that Δ is set by patch size and is not taken to zero: the *O*(Δ^3^) truncation is a gradient expansion, and Eq. (S22) should be read as a coarse-grained lattice equation. Thus, while both speciation and invasion are assumed to be rare in our model (in order for competition to play out before the next speciation or invasion event), one can consider small speciation rate relative to invasion rate, corresponding to small ratios of *F* parameters to *c* parameters, or vice versa.

Finally, we generalize this to the case of a two-dimensional grid of cells, now labeled by continuous coordinates *x, y*. In this case,

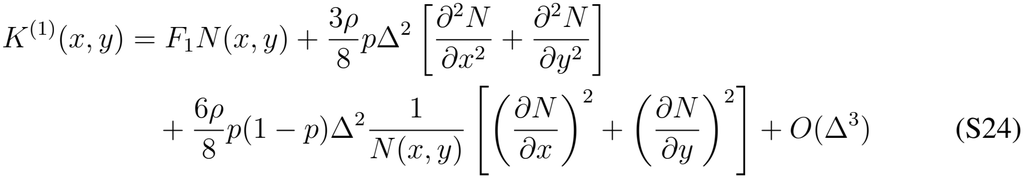

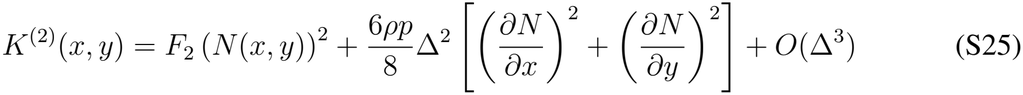

where *ρ* is now divided equally among the eight neighbors of each cell (the prefactors 3*/*8 and 6*/*8 arise from summing the second-order terms of the Taylor expansion over the four axial and four diagonal neighbors; the mixed derivatives cancel by symmetry). Applying Itô’s formula as in one dimension, with ∇^2^*N/N* = ∇^2^*h* + (∇*h*)^2^, the stochastic PDE governing the dynamics of our system in two spatial dimensions becomes:

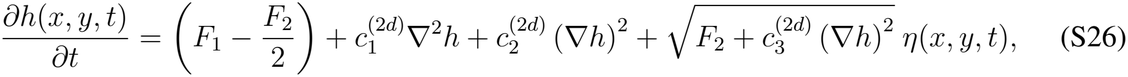

with

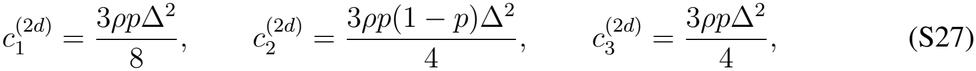

while the *F* parameters are unchanged. As in one dimension, 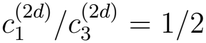, the Itô correction cancels the gradient-squared contribution from ∇^2^*N/N* , and the constant drift is removable.

As noted above, other processes leading to the same form of these transition rates would result in the same kind of equation, meaning that this model is not uniquely tied to life history differences across the landscape. For example, multiple aspects of population structure can impact effective population size, not all of which are necessarily related to life history. On the other hand, for well-mixed local patches, it is not clear that spatial structure can play a role, and population bottlenecks would have to (a) affect different species in distinct ways (i.e. one species would have to be experiencing larger bottlenecks than the other) and (b) would have to be taking place on relatively short, frequent timescales in order to play a consistent role in the outcome of competition on a local patch. For these reasons, the role of life history in determining *σ*^2^ and effective population size may be the most likely mechanism to lead to transition rates of the form above.

#### Numerical Simulation of Spatial Model

##### Model Description

We first consider a 1D (1 × *n*) landscape with periodic boundary conditions, effectively wrapping the domain into a circle by connecting the left and right edges. Each cell *i* on the landscape contains a local patch of *J* = 10 identical individuals, corresponding to an initial frequency of *p* = 1*/J* for a new mutant or a single dispersal event into a new patch. The species occupying cell *i* is indicated by its effective population size, *N*_*i*_. We emphasize that *N*_*i*_ is an effective competitive parameter defined up to a global multiplicative factor—only ratios *N*_*i*_*/N*_*j*_ enter the transition probabilities (Eq. (S28) below)—so it is not a count of individuals and is not constrained by *J*. The patch size *J* enters only through *p* = 1*/J* in the win probabilities, which rescales the coefficients *c*_1_–*c*_3_ of the stochastic PDE without changing its structure. In each simulation timestep, *t*, the transition to timestep *t* + 1 is marked by two independent processes: speciation and invasion. First, a speciation event occurs when a species experiences a mutation and then replaces the old species in the cell. In each cell *i* occupied by species *N*_*i*_, a mutation occurs with probability *β*, resulting in a new species with effective population size 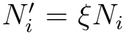or *ξ*^*−*1^*N*_*i*_, where *ξ* ∈ [1, 1 + *α*] for mutation size *α*. The selected value of 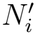 depends on whether the speciation event increases or decreases the effective population size, with each occurring with probability 1*/*2. By Eq. (1), the probability that the new species (*N*_*i*_^*′*^) replaces the previous species 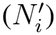 in the cell is

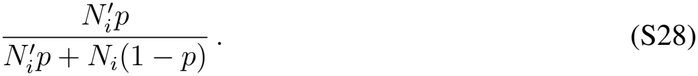

Second, species *N*_*i*_ may invade each of its two neighbors — *N*_*i±*1_. The probability of a successful invasion is given by equation (S28) with 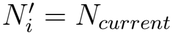 and *N*_*i*_ = *N*_*neighbor*_.

The extension of the numerical simulation to 2D follows directly. The periodic boundary conditions wrap the *n* × *n* landscape into a torus. At each grid cell, (*i, j*), speciation gives rise to 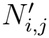 from *N*_*i,j*_ as previously defined. A species *N*_*i,j*_ may invade any of its eight neighbors (horizontal, vertical, and diagonal) with the same probability as defined for the 1D simulation.

##### Parallel Computational Methods

We implemented parallelism using the Global Arrays (GA) Toolkit [7–9]. GA uses a Partitioned Global Address Space (PGAS) programming model, which allows the landscape to be distributed across multiple processors while enabling processors to access remotely stored elements. In this implementation, each processor owns and maintains a square within the landscape. At each timestep, the local processor models the speciation and invasion steps for its grid elements. Synchronization between the processes is enforced at each step to avoid inaccuracy. At the synchronization steps, “ghost” elements for the boundaries are updated. The ghost elements contain data from the edges of the neighboring processes to create a border around the local region. The local storage of the ghost elements allows the invasion step to quickly access the required information. Experiments were performed on NCSA’s Delta supercomputer and Hydro cluster.

#### Numerical Estimation of Spatial Scaling Exponents

##### Numerical Estimation Methods

We estimated the power law exponents relating sample area to two metrics measured at timestep *t* within *L* × *L* landscape samples, *ϕ*, across a range of spatial scales, *L*: species diversity 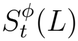 and squared interface width *w*^2^. These metrics are defined as follows.

Diversity 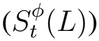: the number of unique species in the sample. Since at least one species is always present, we focus on 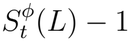, the number of additional species that arise.

Squared width 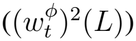: the variance of ‘heights’ *h* = log *N* (a measure of fluctuation) within the *L* × *L* samples [10]:

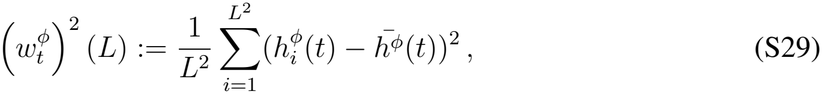

so that the standard roughness scaling *w* ∼ *L*^*χ*^ corresponds to *w*^2^ ∼ *L*^2*χ*^. We use *χ* for the roughness exponent, rather than the *α* customary in the surface-growth literature, because *α* already denotes the mutation-size parameter; the species–area exponent *z* below is the conventional ecological symbol and is unrelated to the KPZ dynamic exponent.

We divided the simulation into 100 measurement intervals, and calculated the above metrics at the end of each interval. We took samples of side length *L* = (2^1*/*2^)^*m*^, such that doubling the landscape side length, *n*, increased the number of sample sizes, *L*, by two. We then averaged over the samples to calculate the mean measure for each interval. Further, we averaged over intervals after the transient state to obtain each of *S*(*L*) and *w*^2^(*L*).

We plotted *S*(*L*)−1 and *w*^2^(*L*) with respect to (*L*−1) in log − log scale in the main text figures because (*L* − 1) is the length-scale bounded by *L* grid cells in a sample. We then applied a linear regression on specific ranges (described next) to obtain estimates of the power law exponents. For the lower phase of *S*(*L*) − 1, we began at *L* = 8 since small samples are sensitive to random fluctuations. The upper phase was measured from the transition point between the two phases to the end of the simulation. The fitting range of *w*^2^(*L*) ranged from *L* = 32 to *L* = *n/*2: small samples were excluded to avoid measuring data sensitive to random fluctuations, and large sample sizes (*L > n/*2) were excluded to avoid error due to a finite size effect, since large samples are highly correlated with each other.

#### Results for Scaling of Species Diversity with Area

When speciation rate and sample length *L* are small, the sample is very likely to fall entirely within the range of a single species, or to overlap two species’ ranges, but not more. In this regime the excess number of species, *S*(*L*) − 1, is to a good approximation the probability that an *L* × *L* sampling window intersects a species range boundary. This observation connects the power-law phase of the species-area relationship to the geometry of range boundaries in our model by a standard box-counting argument [11, 12]. Tile the landscape of side length *n* with (*n/L*)^2^ boxes of side length *L*. If the set of range boundaries has box-counting (fractal) dimension *D*_*f*_ , the number of boxes that intersect it scales as 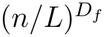 , so the fraction of boxes—equivalently, the probability that a randomly placed window—intersects a boundary scales as 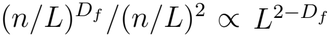. Writing this in terms of area *A* = *L*^2^,

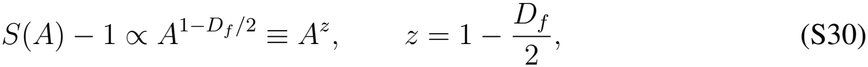

valid at scales small enough that most windows contain at most one boundary. (The exponent therefore depends on the fractal dimension of range boundaries, and not on the scaling of the range of heights within a window, which is governed by the roughness exponent [13, 14].)

Species range boundaries in our model are the lines across which *h* jumps between the values carried by neighboring species. Because the coarse-grained height field is described by a KPZ-like equation, we treat these boundaries as level sets of a two-dimensional KPZ surface, whose box-counting dimension has been shown to be *D*_*f*_ = 4*/*3 [15], and we verify this identification directly in the simulations. To confirm that our simulations generate the same fractal dimension for our species range boundaries, we started by choosing the species with the largest connected distribution and traced its boundary on the landscape. We used the square tracing algorithm to isolate the boundary curve, and calculated the fractal (box-counting) dimension [16] by overlaying the curve onto a grid with mesh size *s* (for *s* = 2, 4, 8, 16) and counting the number of grid boxes, *n*(*s*), containing a piece of the boundary curve. We then performed a linear regression on log *n*(*s*) with respect to log *s* to find the fractal dimension *D* in *n*(*s*) = *s*^*−D*^. Under this analysis, we find a box-counting dimension *D*_*f*_ ≈ 4*/*3.

Putting all of this together, with *D*_*f*_ = 4*/*3 we have *z* = 1 − *D*_*f*_ */*2 = 1*/*3: we predict a species-area relationship at small areas that is proportional to *A*^1*/*3^. In Fig. 1 we show that the lower phase of the species-area relationship does scale as a power law with approximately this exponent. Finally, the upper phase of the SAR asymptotes to a linear relationship with sample area.

**Figure S1:**
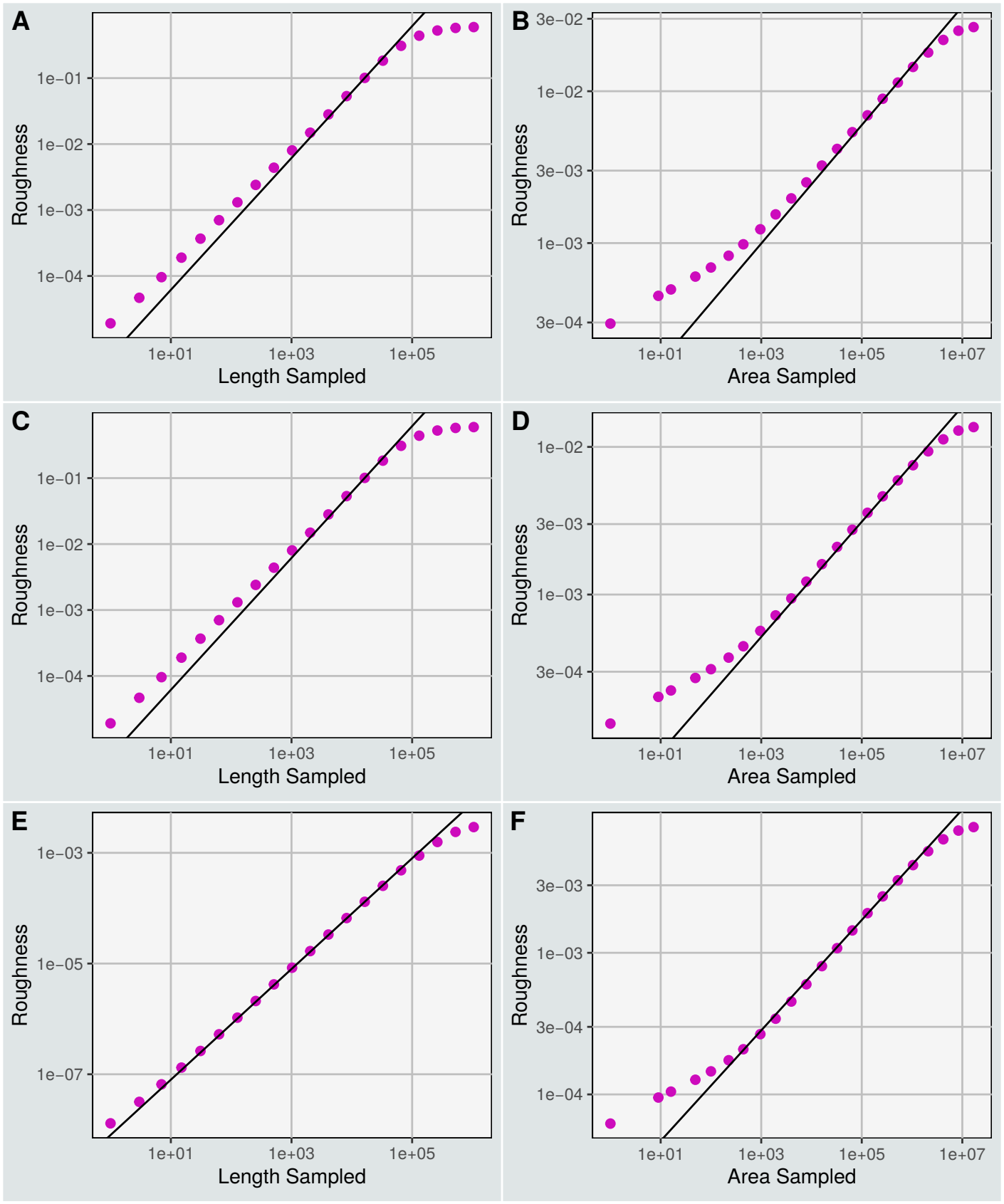
1D and 2D scaling of roughness with area. Using the same simulation process as in Fig. 1 in the main text (described above in Methods), we show the squared interface width *w*^2^ of *h* = − log *σ*^2^, the key life history variable determining the outcome of competition in our model. Given that our spatial model can be approximated by a stochastic PDE that resembles the KPZ equation, we might expect that the scaling of *w*^2^ with sample size will match the expected KPZ roughness exponents in 1D and 2D (black solid lines), *w*^2^ ∼ *L*^2*χ*^. In 1D, *χ* = 1*/*2, so that *w*^2^ scales as sample length raised to the power 1, as shown in the left-hand panels for three different speciation rates (10^*−*4^,10^*−*7^,10^*−*10^); as noted in the main text, this exponent is shared with the Edwards–Wilkinson equation and is a check on the derivation rather than a test of the nonlinearity. In 2D, *χ* ≃ 0.39 [10], so that *w*^2^ scales as sample area *A* = *L*^2^ to approximately the power 0.39, shown in the solid black lines in the right-hand panels, for speciation rates (10^*−*4^,10^*−*5^,10^*−*6^). Both cases show a finite size effect as sample size approaches system size, and a departure from KPZ scaling at small scales. Both dimensions show scaling consistent with the KPZ equation at intermediate scales, with approximate convergence to the KPZ exponent as speciation rate decreases.

#### Results for Spatial Sampling of Species Abundances

We took a purely numerical approach to predicting species abundances using our model. We simulated our spatial model until steady state was reached, and then sampled square sets of patches of a fixed size, from multiple locations within a 2048 × 2048 landscape, and from 16 independent replicates of the same process. For each sample we identified the number of distinct species found, *S*, logged the values of *σ*^2^ for each species and computed the mean 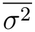.

Based on our life history complementarity baseline, Eq. (4), we computed a rescaled predictor of relative abundance for species *i*: 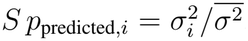. We grouped observations corresponding to bins of similar *S p*_predicted_, and computed the average relative abundance for species within each bin, also averaged over spatial locations and replicates. Because 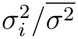 is centered on 1 within every sample by construction, the location of the peak in Fig. 2A carries no information; the informative features are the shape of the fall-off on either side of the peak and the range of the predictor covered, which reflects the spread of *σ*^2^ within a sample at the speciation rate shown. The results are shown in Fig. 2A.

#### Temporal Scaling Behavior

##### The Edge-Length Abundance Distribution

The Edge-length Abundance Distribution (EAD), shown in Fig. S2 is defined by focusing on all clades with a given, fixed number of descendant tips, *k*. For example, all tips belong to a clade with *k* = 1, and a subset of tips may also belong to clades with *k* = 2, 3, etc. For this tree, there are clades with 1, 2 and 4 descendant tips. For each fixed value of *k, S*(*k*) is then the sum of the edge lengths between the node defining each clade, and its immediate ancestor [17]. Edges are labeled by their lengths, with the sum for each clade size, *k*, appearing in the right-hand column of the table—one could therefore also think of this as an Edge-length Clade-size Distribution. Finally, we note that the EAD is equivalent to the Site Frequency Spectrum in the well-known infinite sites population genetics model.

The vascular plant tree was drawn from the R package “V.PhyloMaker”, based on 74531 vascular plants from original references [18, 19]. For this empirical tree, and for the numerical simulations, we computed the Edge-length Abundance Distribution (EAD) as described in [17], described above, and shown in Fig. S2. We then used a maximum likelihood method for fitting power law exponents to this distribution for each sample, due to its accuracy and performance advantage over other methods for fitting power law frequency distributions (see e.g. [20]). One complication in fitting the EAD is that for each value of *k, S*(*k*) is weighted by branch length. So it takes a real value, rather than an integer number of counts. To compute an effective number of counts for each value of *k*, we split up each branch length into discrete segments, with grain size chosen to match the smallest branch length between any two nodes (or node and tip) in the tree. So, a long branch length with three tips downstream will correspond to a large number of ‘counts’ of three tips—we generate a number of counts proportional to the branch length. Using this count data, we then apply the maximum likelihood method described in [21], which assumes the probability of a single observation having a number of tips, *k* as,

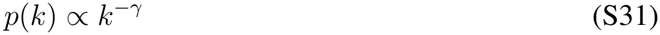

and maximizes the likelihood corresponding to a large number of observations,

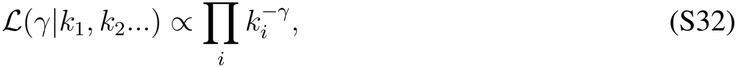

with respect to *γ* (we write the EAD exponent as *γ* to avoid confusion with the mutation-size parameter *α* used elsewhere).

**Figure S2:**
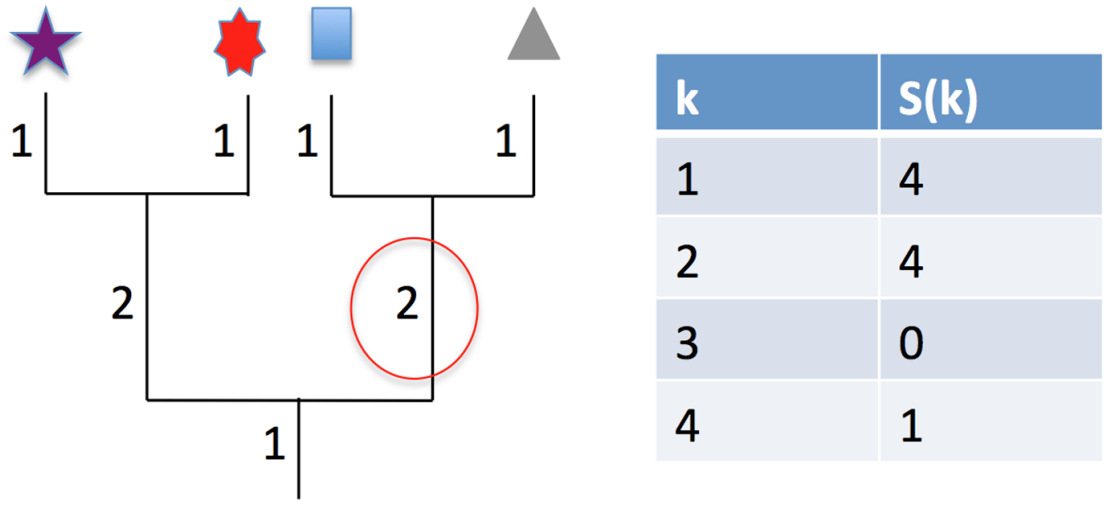
The Edge-Length Abundance Distribution, *S*(*k*), for a community with four individuals, adapted from [17]. All edges are labeled by their length, and the table shows the total edge-length summed across all edges with a given number of downstream tips. Number of tips appears in the left column, and the total edge-length associated with that number of tips, *S*(*k*), is shown in the right column. For example, the circled edge has length two, and has two tips downstream, and therefore contributes length 2 to *S*(2).

## References and Notes

[1] J. H. Brown. Macroecology. University of Chicago Press, Chicago, 1995.

[2] O. Arrhenius. Species and area. J Ecol, 9:95–99, 1921.

[3] Frank W Preston. The canonical distribution of commonness and rarity: Part I. Ecology, 43 (2):185–215, 1962.

[4] E. Connor and E. McCoy. The statistics and biology of the species-area relationship. Am Nat, 113:791–833, 1979.

[5] M. L. Rosenzweig. Species Diversity in Space and Time. Cambridge University Press, Cambridge, 1995.

[6] Eric L Charnov and David Berrigan. Dimensionless numbers and life history evolution: age of maturity versus the adult lifespan. Evolutionary Ecology, 4(3):273–275, 1990.

[7] Brian J Enquist, Geoffrey B West, Eric L Charnov, and James H Brown. Allometric scaling of production and life-history variation in vascular plants. Nature, 401(6756):907–911, 1999.

[8] Roberto Salguero-Gómez, Owen R Jones, Eelke Jongejans, Simon P Blomberg, David J Hodgson, Cyril Mbeau-Ache, Pieter A Zuidema, Hans de Kroon, and Yvonne M Buckley. Fast–slow continuum and reproductive strategies structure plant life-history variation worldwide. Proceedings of the National Academy of Sciences, 113(1):230–235, 2016.

[9] Geoffrey B West, James H Brown, and Brian J Enquist. A general model for the origin of allometric scaling laws in biology. Science, 276(5309):122–126, 1997.

[10] James H Brown, James F Gillooly, Andrew P Allen, Van M Savage, and Geoffrey B West. Toward a metabolic theory of ecology. Ecology, 85(7):1771–1789, 2004.

[11] John Damuth. Population density and body size in mammals. Nature, 290(5808):699–700, 1981.

[12] Ethan P White, SK Morgan Ernest, Andrew J Kerkhoff, and Brian J Enquist. Relationships between body size and abundance in ecology. Trends in Ecology & Evolution, 22(6):323–330, 2007.

[13] JP O’Dwyer, JK Lake, A Ostling, VM Savage, and JL Green. An integrative framework for stochastic, size-structured community assembly. Proc Natl Acad Sci, 106:6170–6175, 2009.

[14] John C Willis and G Udny Yule. Some statistics of evolution and geographical distribution in plants and animals, and their significance. Nature, 109(2728):177–179, 1922.

[15] GU Yule. A mathematical theory of evolution, based on the conclusions of Dr JC Willis. Philos Trans Roy Soc London B, 213:21–87, 1924.

[16] B Burlando. The Fractal Geometry of Evolution. Journal of Theoretical Biology, 163: 161–172, 1993.

[17] JP O’Dwyer, SW Kembel, and JL Green. Phylogenetic diversity theory sheds light on the structure of complex microbial communities. PLoS Computational Biology, page 8(12): e1002832, 2012.

[18] JP O’Dwyer, TJ Sharpton, and SW Kembel. Backbones of Evolutionary History Test Biodiversity Theory in Microbial Communities. Proceedings of the National Academy of Sciences, 112:8356–8361, 2015.

[19] Alice Doucet Beaupré and James P O’Dwyer. Widespread punctuated evolution in microbial communities. arXiv preprint 1706.01138, 2017.

[20] S. P. Hubbell. The Unified Neutral Theory of Biodiversity and Biogeography. Princeton University Press, 2001.

[21] J Rosindell, SP Hubbell, and RS Etienne. The unified neutral theory of biodiversity and biogeography at age ten. Trends Ecol Evol, 26:340–348, 2011.

[22] JP O’Dwyer and R Chisholm. Neutral Theory and Beyond. In Encyclopedia of Biodiversity. Elsevier, 2013.

[23] I. Volkov, J. R. Banavar, S. P. Hubbell, and A. Maritan. Neutral theory and relative species abundance in ecology. Nature, 424:1035–1037, 2003.

[24] James P O’Dwyer and Stephen J Cornell. Cross-scale neutral ecology and the maintenance of biodiversity. Scientific Reports, 8(1):1–8, 2018.

[25] Rick Durrett and Simon Levin. Spatial models for species-area curves. Journal of Theoretical Biology, 179(2):119–127, 1996.

[26] J. Rosindell and S. J. Cornell. Species-area relationships from a spatially explicit neutral model in an infinite landscape. Ecol Lett, 10:586–595, 2007.

[27] Sean Nee. The neutral theory of biodiversity: Do the numbers add up? Functional Ecology, 19(1):173–176, 2005. ISSN 02698463.

[28] R.A. Chisholm and J.P. O’Dwyer. Species ages in neutral biodiversity models. Theoretical Population Biology, 93:85–94, 2014.

[29] Ryan A. Chisholm, Richard Condit, K. Abd. Rahman Patrick J. Baker, Sarayudh Bunyavejchewin, Yu-Yun Chen, George Chuyong, H. S. Dattaraja, Stuart Davies, Corneille E. N. Ewango, C. V. S. Gunatilleke, I. A. U. Nimal Gunatilleke, Stephen Hubbell, David Kenfack, Somboon Kiratiprayoon, Yiching Lin, Jean-Remy Makana, Nantachai Pongpattananurak, Sandeep Pulla, Ruwan Punchi-Manage, Raman Sukumar, Sheng-Hsin Su, I-Fang Sun, H. S. Suresh, Sylvester Tan, Duncan Thomas, and Sandra Yap.Temporal variability of forest communities: empirical estimates of population change in 4000 tree species. Ecology Letters, 17:855–865, 2014.

[30] Tak Fung, James P O’Dwyer, Kassim Abd Rahman, Christine D Fletcher, and Ryan A Chisholm. Reproducing static and dynamic biodiversity patterns in tropical forests: the critical role of environmental variance. Ecology, 97(5):1207–1217, 2016.

[31] Kenneth Jops, James W. Dalling, and James P. O’Dwyer. Life history is a key driver of temporal fluctuations in tropical tree abundances. Proceedings of the National Academy of Sciences, 122(4):e2422348122, 2025.

[32] Tucker J Furniss, Andrew J Larson, and James A Lutz. Reconciling niches and neutrality in a subalpine temperate forest. Ecosphere, 8(6):e01847, 2017.

[33] Robert E Ricklefs and Martin Wikelski. The physiology/life-history nexus. Trends in Ecology & Evolution, 17(10):462–468, 2002.

[34] James H Brown. Two decades of homage to santa rosalia: toward a general theory of diversity. American Zoologist, 21(4):877–888, 1981.

[35] Xiao Xiao, James P O’Dwyer, and Ethan P White. Comparing process-based and constraint-based approaches for modeling macroecological patterns. Ecology, 97(5):1228–1238, 2016.

[36] James P O’Dwyer, Andrew Rominger, and Xiao Xiao. Reinterpreting maximum entropy in ecology: a null hypothesis constrained by ecological mechanism. Ecology letters, 20(7): 832–841, 2017.

[37] Pablo A Marquet, Sergio A Navarrete, and Juan C Castilla. Scaling population density to body size in rocky intertidal communities. Science, 250(4984):1125–1127, 1990.

[38] Joel E Cohen, Tomas Jonsson, and Stephen R Carpenter. Ecological community description using the food web, species abundance, and body size. Proceedings of the national academy of sciences, 100(4):1781–1786, 2003.

[39] James H Brown and James F Gillooly. Ecological food webs: high-quality data facilitate theoretical unification. Proceedings of the National Academy of Sciences, 100(4):1467–1468, 2003.

[40] Tim M Blackburn and Kevin J Gaston. A critical assessment of the form of the interspecific relationship between abundance and body size in animals. Journal of Animal Ecology, 66: 233–249, 1997.

[41] Mark D Pagel, Paul H Harvey, and HCJ Godfray. Species-abundance, biomass, and resource-use distributions. The American Naturalist, 138(4):836–850, 1991.

[42] Henry David Thoreau. The Succession of Forest Trees, and Wild Apples. Houghton, Mifflin and Company, Boston, 1887. With a biographical sketch by Ralph Waldo Emerson.

[43] Henry Chandler Cowles. The ecological relations of the vegetation on the sand dunes of lake michigan. part i.-geographical relations of the dune floras. Botanical gazette, 27(2): 95–117, 1899.

[44] Stephen Jay Gould and Niles Eldredge. Punctuated equilibria: the tempo and mode of evolution reconsidered. Paleobiology, pages 115–151, 1977.

[45] H Morlon, T Parsons, and J Plotkin. Reconciling molecular phylogenies with the fossil record. Proc Natl Acad Sci, 109:327–332, 2011.

[46] RS Etienne and B Haegeman. A Conceptual and Statistical Framework for Adaptive Radiations with a Key Role for Diversity Dependence. Am Nat, 180:1–30, 2012.

[47] RA Neher and O Hallatschek. Genealogies of rapidly adapting populations. Proc Natl Acad Sci, 110:437–442, 2013.

[48] Eric Lewitus and Helene Morlon. Characterizing and comparing phylogenies from their laplacian spectrum. Systematic biology, 65(3):495–507, 2016.

[49] James V Robinson and Walter D Valentine. The concepts of elasticity, invulnerability and invadability. Journal of Theoretical Biology, 81(1):91–104, 1979.

[50] WM Post and SL Pimm. Community assembly and food web stability. Mathematical Biosciences, 64(2):169–192, 1983.

[51] Lev R Ginzburg, H Reşit Akçakaya, and Junhyong Kim. Evolution of community structure: competition. Journal of theoretical biology, 133(4):513–523, 1988.

[52] Guido Caldarelli, Paul G Higgs, and Alan J McKane. Modelling coevolution in multispecies communities. Journal of Theoretical Biology, 193(2):345–358, 1998.

[53] N. Loeuille and M. Loreau. Ecolutionary emergence of size-structured food webs. Proc Natl Acad Sci, 102:5761–5766, 2005.

[54] Christian Guill and Barbara Drossel. Emergence of complexity in evolving niche-model food webs. Journal of Theoretical Biology, 251(1):108–120, 2008.

[55] Michael E Fisher. Renormalization group theory: Its basis and formulation in statistical physics. Reviews of Modern Physics, 70(2):653, 1998.

[56] David Wolpert, Eric Libby, Joshua A Grochow, and Simon DeDeo. The many faces of state space compression. In Sara Imari Walker, editor, From matter to life: information and causality, chapter 10, pages 199–243. Cambridge University Press, Cambridge, 2017.

[57] Kenneth Jops and James P O’Dwyer. Life history complementarity and the maintenance of biodiversity. Nature, 618:986–991, 2023.

[58] Mehran Kardar, Giorgio Parisi, and Yi-Cheng Zhang. Dynamic scaling of growing interfaces. Physical Review Letters, 56(9):889, 1986.

[59] Enzo Marinari, Andrea Pagnani, and Giorgio Parisi. Critical exponents of the KPZ equation via multi-surface coding numerical simulations. Journal of Physics A: Mathematical and General, 33(46):8181, 2000.

[60] Tomohiro Sasamoto and Herbert Spohn. One-dimensional Kardar–Parisi–Zhang equation: an exact solution and its universality. Physical Review Letters, 104(23):230602, 2010.

[61] Martin Hairer. Solving the KPZ equation. Annals of Mathematics, pages 559–664, 2013.

[62] Lauren O’Malley, G. Korniss, and Thomas Caraco. Ecological invasion, roughened fronts, and a competitor’s extreme advance: integrating stochastic spatial-growth models. Bulletin of Mathematical Biology, 71(5):1160–1188, 2009. doi: 10.1007/s11538-009-9398-6.

[63] Andrew J. Allstadt, Jonathan A. Newman, Jonathan A. Walter, G. Korniss, and Thomas Caraco. Spatial competition: roughening of an experimental interface. Scientific Reports, 6:29908, 2016. doi: 10.1038/srep29908.

[64] EDEN Murray. A two-dimensional growth process. In Fourth Berkeley symposium on mathematical statistics and probability, pages 223–239, 1961.

[65] Kwangho Park and ByungNam Kahng. Exact derivation of the kardar-parisi-zhang equation for the restricted solid-on-solid model. Physical Review E, 51(1):796, 1995.

[66] Martin Hairer, Jan Maas, and Hendrik Weber. Approximating rough stochastic pdes. Communications on Pure and Applied Mathematics, 67(5):776–870, 2014.

[67] Martin Hairer and Weijun Xu. Large scale limit of interface fluctuation models. The Annals of Probability, 47(6):3478–3550, 2019.

[68] David Tilman. Niche tradeoffs, neutrality, and community structure: a stochastic theory of resource competition, invasion, and community assembly. Proceedings of the National Academy of Sciences, 101(30):10854–10861, 2004.

[69] P. Chesson. Mechanisms of maintenance of species diversity. Annual Review of Ecology and Systematics, 31:343–366, 2000.

[70] Russell Lande, Steinar Engen, and Bernt-Erik Sæther. Stochastic Population Dynamics in Ecology and Conservation. Oxford University Press, Oxford, 2003. doi: 10.1093/acprof:oso/9780198525257.001.0001.

[71] James P O’Dwyer, James A Lutz, Tyler Schappe, Dana Alegre, Andrew N Black, Niklaus J Grünwald, and F Andrew Jones. Genomic demography predicts community dynamics in a temperate montane forest. Science, 389(6766):eadu6396, 2025.

[72] R. MacArthur and E. O. Wilson. An equilibrium theory of insular zoogeography. Evolution, 17:373–387, 1963.

[73] Ilkka Hanski. Metapopulation dynamics. Nature, 396(6706):41–49, 1998.

[74] Mathew A Leibold, Marcel Holyoak, Nicolas Mouquet, Priyanga Amarasekare, Jonathan M Chase, Martha F Hoopes, Robert D Holt, Jonathan B Shurin, Richard Law, David Tilman, et al. The metacommunity concept: a framework for multi-scale community ecology. Ecology Letters, 7(7):601–613, 2004. doi: 10.1111/j.1461-0248.2004.00608.x.

[75] Zhijie Feng, Emmy Blumenthal, Pankaj Mehta, and Akshit Goyal. A theory of ecological invasions and its implications for eco-evolutionary dynamics. Proceedings of the National Academy of Sciences, 122(49):e2505850122, 2025. doi: 10.1073/pnas.2505850122.

[76] Nicolaas G Van Kampen. The expansion of the master equation. Advances in Chemical Physics, 34:245, 1976.

[77] Jakub Otwinowski and Joachim Krug. Clonal interference and muller’s ratchet in spatial habitats. Physical Biology, 11(5):056003, 2014.

[78] Jerome Chave, Helene C. Muller-Landau, and Simon Levin. Comparing classical community models: theoretical consequences for patterns of diversity. The American Naturalist, 159(1):1–23, 2002. doi: 10.1086/324112.

[79] RM May. Patterns of species abundance and diversity. In Ecology and Evolution of Communities. Belknap Press, 1975.

[80] Kostas A Triantis, François Guilhaumon, and Robert J Whittaker. The island species–area relationship: biology and statistics. Journal of Biogeography, 39(2):215–231, 2012.

[81] David Storch. The theory of the nested species–area relationship: geometric foundations of biodiversity scaling. Journal of Vegetation Science, 27(5):880–891, 2016.

[82] Hewett Cottrell Watson. Cybele Britannica: or british plants and their geographical relations, volume 4. Longman, & Company, 1847.

[83] Petr Keil, David Storch, and Walter Jetz. On the decline of biodiversity due to area loss.Nature Communications, 6(1):8837, 2015.

[84] Ryan A Chisholm, Felix Lim, Yi Shuen Yeoh, Wei Wei Seah, Richard Condit, and James Rosindell. Species–area relationships and biodiversity loss in fragmented landscapes. Ecology Letters, 21(6):804–813, 2018.

[85] Fangliang He and Stephen P Hubbell. Species–area relationships always overestimate extinction rates from habitat loss. Nature, 473(7347):368–371, 2011.

[86] D Storch, P Keil, and W Jetz. Universal species–area and endemics–area relationships at continental scales. Nature, 488:78–81, 2012.

[87] Frank W Preston. Time and space and the variation of species. Ecology, 41(4):611–627, 1960.

[88] Jessica L Green, Andrew J Holmes, Mark Westoby, Ian Oliver, David Briscoe, Mark Dangerfield, Michael Gillings, and Andrew J Beattie. Spatial scaling of microbial eukaryote diversity. Nature, 432(7018):747–750, 2004.

[89] Héctor García Martín and Nigel Goldenfeld. On the origin and robustness of power-law species–area relationships in ecology. Proceedings of the National Academy of Sciences, 103(27):10310–10315, 2006.

[90] Sandro Azaele, Samir Suweis, Jacopo Grilli, Igor Volkov, Jayanth R Banavar, and Amos Maritan. Statistical mechanics of ecological systems: Neutral theory and beyond. Reviews of Modern Physics, 88(3):035003, 2016.

[91] AA Saberi, MD Niry, SM Fazeli, MR Rahimi Tabar, and S Rouhani. Conformal invariance of isoheight lines in a two-dimensional kardar-parisi-zhang surface. Physical Review E, 77 (5):051607, 2008.

[92] JP O’Dwyer and JL Green. Field theory for biogeography: a spatially-explicit model for predicting patterns of biodiversity. Ecology Letters, 13:87–95, 2010.

[93] Robert MacArthur. On the relative abundance of species. The American Naturalist, 94(874): 25–36, 1960.

[94] Jonathan M Chase and Jonathan A Myers. Disentangling the importance of ecological niches from stochastic processes across scales. Philosophical Transactions of the Royal Society B: Biological Sciences, 366(1576):2351–2363, 2011.

[95] Brian J McGill, Rampal S Etienne, John S Gray, David Alonso, Marti J Anderson, Habtamu Kassa Benecha, Maria Dornelas, Brian J Enquist, Jessica L Green, Fangliang He,A Hurlbert, A Magurran, P Marquet, B Maurer, A Ostling, C Soykan, KI Ugland, and EP White. Species abundance distributions: moving beyond single prediction theories to integration within an ecological framework. Ecology Letters, 10(10):995–1015, 2007.

[96] Ronald A Fisher, A Steven Corbet, and Carrington B Williams. The relation between the number of species and the number of individuals in a random sample of an animal population. The Journal of Animal Ecology, 12:42–58, 1943.

[97] Frank W Preston. The commonness, and rarity, of species. Ecology, 29(3):254–283, 1948.

[98] Robert H MacArthur. On the relative abundance of bird species. Proceedings of the National Academy of Sciences, 43(3):293–295, 1957.

[99] Mutsunori Tokeshi. Niche apportionment or random assortment: species abundance patterns revisited. The Journal of Animal Ecology, pages 1129–1146, 1990.

[100] Tak Fung, Jayant Pande, Nadav M Shnerb, James P O’Dwyer, and Ryan A Chisholm. Processes governing species richness in communities exposed to temporal environmental stochasticity: A review and synthesis of modelling approaches. Mathematical Biosciences, page 109131, 2023.

[101] James Rosindell, Stephen P Hubbell, Fangliang He, Luke J Harmon, and Rampal S Etienne. The case for ecological neutral theory. Trends in Ecology & Evolution, 27(4):203–208, 2012.

[102] John Damuth. Interspecific allometry of population density in mammals and other animals: the independence of body mass and population energy-use. Biological Journal of the Linnean Society, 31(3):193–246, 1987.

[103] Robert Henry Peters and Karen Wassenberg. The effect of body size on animal abundance. Oecologia, 60:89–96, 1983.

[104] Francis Juanes. Population density and body size in birds. The American Naturalist, 128 (6):921–929, 1986.

[105] Brian J Enquist, James H Brown, and Geoffrey B West. Allometric scaling of plant energetics and population density. Nature, 395(6698):163–165, 1998.

[106] Kira Yoda. Self-thinning in overcrowded pure stands under cultivated and natural conditions (intraspecific competition among higher plants xi.). J. Biol. Osaka City Univ. D., 14:107–129, 1963.

[107] Max Kleiber. Body size and metabolic rate. Physiological Reviews, 27(4):511–541, 1947.

[108] Geoffrey B West, James H Brown, and Brian J Enquist. A general model for the structure and allometry of plant vascular systems. Nature, 400(6745):664–667, 1999.

[109] John H Lawton. What is the relationship between population density and body size in animals? Oikos, pages 429–434, 1989.

[110] Pablo A Marquet, Sergio A Navarrete, and Juan C Castilla. Body size, population density, and the energetic equivalence rule. Journal of Animal Ecology, pages 325–332, 1995.

[111] Sabrina E Russo, Scott K Robinson, and John Terborgh. Size-abundance relationships in an amazonian bird community: implications for the energetic equivalence rule. The American Naturalist, 161(2):267–283, 2003.

[112] HélénèCyr, John A Downing, and Robert H Peters. Density-body size relationships in local aquatic communities. Oikos, pages 333–346, 1997.

[113] Peter Cotgreave. The relation between body size and abundance in a bird community: the effects of phylogeny and competition. Proceedings of the Royal Society of London. Series B: Biological Sciences, 256(1346):147–149, 1994.

[114] Peter Cotgreave. The relationship between body size and population abundance in animals.Trends in Ecology & Evolution, 8(7):244–248, 1993.

[115] Timothy Halpin-Healy and George Palasantzas. Universal correlators and distributions as experimental signatures of 2+ 1 kardar-parisi-zhang growth. arXiv preprint 1403.7509, 2014.

[116] Daniel Pauly. On the interrelationships between natural mortality, growth parameters, and mean environmental temperature in 175 fish stocks. ICES journal of Marine Science, 39(2): 175–192, 1980.

[117] Andy Purvis and Paul H Harvey. Mammal life-history evolution: a comparative test of charnov’s model. Journal of Zoology, 237(2):259–283, 1995.

[118] Eric Charnov. Evolution of mammal life histories. Evolutionary Ecology Research, 3:521–535, 2001.

[119] James H Brown, Andrew P Allen, and James F Gillooly. The metabolic theory of ecology and the role of body size in marine and freshwater ecosystems. Body size: the structure and function of aquatic ecosystems, pages 1–15, 2007.

[120] Ian A Hatton, Andy P Dobson, David Storch, Eric D Galbraith, and Michel Loreau. Linking scaling laws across eukaryotes. Proceedings of the National Academy of Sciences, 116(43): 21616–21622, 2019.

[121] EA Herrada, CJ Tessone, K Klemm, VM Equiluz, and E Hernandez-Garcia. Universal Scaling in the Branching of the Tree of Life. PLoS One, 3:e2757, 2008.

[122] Ernst Mayr. Two empires or three? Proceedings of the National Academy of Sciences, 95 (17):9720–9723, 1998.

[123] WJ Ewens. A note on the sampling theory for infinite alleles and infinite sites models.Theoretical Population Biology, 6(2):143–148, 1974.

[124] N Berestycki. Recent Progress in Coalescent Theory. Ensaios Matematicos, 16:1–193, 2009.

[125] Erwin Bolthausen and A-S Sznitman. On ruelle’s probability cascades and an abstract cavity method. Communications in Mathematical Physics, 197(2):247–276, 1998.

[126] J Pitman. Coalescents with multiple collisions. The Annals of Probability, 27:1870–1902, 1999.

[127] Stephen A Smith and Joseph W Brown. Constructing a broadly inclusive seed plant phylogeny. American Journal of Botany, 105(3):302–314, 2018.

[128] Amy E Zanne, David C Tank, William K Cornwell, Jonathan M Eastman, Stephen A Smith, Richard G FitzJohn, Daniel J McGlinn, Brian C O’Meara, Angela T Moles, Peter B Reich, et al. Three keys to the radiation of angiosperms into freezing environments. Nature, 506 (7486):89–92, 2014. doi: 10.1038/nature12872.

[129] DJ Aldous. Models and Descriptive Statistics for Phylogenetic Trees, from Yule to Today.Statistical Science, 16:1–20, 2001.

[130] Aaron Clauset, Cosma Rohilla Shalizi, and Mark EJ Newman. Power-law distributions in empirical data. SIAM review, 51(4):661–703, 2009.

[131] Chi Xue, Zhiru Liu, and Nigel Goldenfeld. Scale-invariant topology and bursty branching of evolutionary trees emerge from niche construction. Proceedings of the National Academy of Sciences, 117(14):7879–7887, 2020.

[132] Andrew P Allen and Ethan P White. Effects of range size on species–area relationships.Evolutionary Ecology Research, 5:493–499, 2003.

[133] Moises Exposito-Alonso, Tom R Booker, Lucas Czech, Lauren Gillespie, Shannon Hateley, Christopher C Kyriazis, Patricia LM Lang, Laura Leventhal, David Nogues-Bravo, Veronica Pagowski, et al. Genetic diversity loss in the anthropocene. Science, 377(6613):1431–1435, 2022.

[134] Kazumasa A Takeuchi. An appetizer to modern developments on the Kardar-Parisi-Zhang universality class. Physica A: Statistical Mechanics and its Applications, 504:77–105, 2018.

## References

[1] Kenneth Jops and James P O’Dwyer. Life history complementarity and the maintenance of biodiversity. Nature, 618:986–991, 2023.

[2] John H Gillespie. Natural selection for within-generation variance in offspring number. Genetics, 76(3):601–606, 1974.

[3] Motoo Kimura. On the probability of fixation of mutant genes in a population. Genetics, 47 (6):713–719, 1962. doi: 10.1093/genetics/47.6.713.

[4] Russell Lande, Steinar Engen, and Bernt-Erik Sæther. Stochastic Population Dynamics in Ecology and Conservation. Oxford University Press, Oxford, 2003. doi: 10.1093/acprof:oso/9780198525257.001.0001.

[5] Zhijie Feng, Emmy Blumenthal, Pankaj Mehta, and Akshit Goyal. A theory of ecological invasions and its implications for eco-evolutionary dynamics. Proceedings of the National Academy of Sciences, 122(49):e2505850122, 2025. doi: 10.1073/pnas.2505850122.

[6] Kwangho Park and ByungNam Kahng. Exact derivation of the kardar-parisi-zhang equation for the restricted solid-on-solid model. Physical Review E, 51(1):796, 1995.

[7] Manojkumar Krishnan, Bruce Palmer, Abhinav Vishnu, Sriram Krishnamoorthy, Jeff Daily, and Daniel Chavarria. The global arrays user manual, 2012.

[8] Global arrays programming models, https://hpc.pnl.gov/globalarrays/, 2017.

[9] Jarek Nieplocha, Bruce Palmer, Vinod Tipparaju, Manojkumar Krishnan, Harold Trease, and Edoardo Aprà. Advances, applications and performance of the global arrays shared memory programming toolkit. The International Journal of High Performance Computing Applications, 20(2):203–231, 2006.

[10] Enzo Marinari, Andrea Pagnani, and Giorgio Parisi. Critical exponents of the KPZ equation via multi-surface coding numerical simulations. Journal of Physics A: Mathematical and General, 33(46):8181, 2000.

[11] William E. Kunin. Extrapolating species abundance across spatial scales. Science, 281(5382): 1513–1515, 1998. doi: 10.1126/science.281.5382.1513.

[12] Arnošt L. Šizling and David Storch. Power-law species–area relationships and self-similar species distributions within finite areas. Ecology Letters, 7(1):60–68, 2004. doi: 10.1046/j.1461-0248.2003.00549.x.

[13] Satya N. Majumdar and Alain Comtet. Exact maximal height distribution of fluctuating interfaces. Physical Review Letters, 92(22):225501, 2004. doi: 10.1103/PhysRevLett.92.225501.

[14] Satya N. Majumdar and Alain Comtet. Airy distribution function: from the area under a Brownian excursion to the maximal height of fluctuating interfaces. Journal of Statistical Physics, 119(3–4):777–826, 2005. doi: 10.1007/s10955-005-3022-4.

[15] AA Saberi, MD Niry, SM Fazeli, MR Rahimi Tabar, and S Rouhani. Conformal invariance of isoheight lines in a two-dimensional kardar-parisi-zhang surface. Physical Review E, 77 (5):051607, 2008.

[16] Heinz-Otto Peitgen, Hartmut Jürgens, Dietmar Saupe, and Mitchell J Feigenbaum. Chaos and Fractals: New Frontiers of Science. Springer, 2004.

[18] Stephen A Smith and Joseph W Brown. Constructing a broadly inclusive seed plant phylogeny. American Journal of Botany, 105(3):302–314, 2018.

[19] Amy E Zanne, David C Tank, William K Cornwell, Jonathan M Eastman, Stephen A Smith, Richard G FitzJohn, Daniel J McGlinn, Brian C O’Meara, Angela T Moles, Peter B Reich, et al. Three keys to the radiation of angiosperms into freezing environments. Nature, 506 (7486):89–92, 2014. doi: 10.1038/nature12872.

[20] Ethan P White, Brian J Enquist, and Jessica L Green. On estimating the exponent of powerlaw frequency distributions. Ecology, 89(4):905–912, 2008.

[21] Aaron Clauset, Cosma Rohilla Shalizi, and Mark EJ Newman. Power-law distributions in empirical data. SIAM review, 51(4):661–703, 2009.

